# Structural basis for PI3KC3-C1-WIPI2 Positive Feedback in Autophagy

**DOI:** 10.64898/2026.12.23.776503

**Authors:** Yongjia Duan, Ainara Claveras Cabezudo, Shuixia Tan, Isaac Jackson Allen, Zephyr Enzo Wang, Branden J.H Mei, Gerhard Hummer, James H. Hurley

## Abstract

Autophagy initiation has been proposed to proceed through a series of self-reinforcing positive feedback loops involving the PI3KC3-C1 lipid kinase complex, the PI3P-binding WIPI proteins, and other factors. The existence of a feedback loop in which PI3KC3-C1 produces PI3P, PI3P recruits WIPI2, and membrane-associated WIPI2 accelerates further PI3P production by PI3KC3-C1 has been demonstrated biochemically. However, its role in cells has not been established. Here, we elucidated the structural basis for this circuit using AlphaFold modeling coupled to molecular dynamics (MD) simulation and verified by mutagenesis and *in vitro* reconstitution. ATG14 residues 232-250 dock onto the WIPI2 β-propeller between blades 2 and 3. Conserved ATG14 residues Leu237, Glu239, Ala240 and Trp250 are collectively essential for WIPI2 binding. Mutating these residues blocks positive feedback between PI3KC3-C1 and WIPI2d, as shown by *in vitro* reconstitution on GUVs. In ATG14-knockout cells, expression of the WIPI2-binding defective ATG14 impaired both starvation-induced autophagic flux and OA- or DFP-induced mitophagy. These findings demonstrate that PI3KC3-C1-WIPI2 positive feedback contributes to the initiation of multiple forms of autophagy in cells.

## Introduction

Macroautophagy, hereafter autophagy, is a degradative intracellular process that encloses cytoplasmic cargo, such as protein aggregates, damaged mitochondria, and pathogens, within a double membrane autophagosome and then delivers it to the lysosome for recycling. Dysfunction of this process is associated with the accumulation of damaged mitochondria (1) and abnormal protein aggregates, which are the hallmarks of neurodegenerative diseases, such as Alzheimer’s disease and Parkinson’s disease (2–4). Promoting autophagic clearance of harmful materials is hypothesized to be beneficial for the prevention and treatment of these diseases and a deeper understanding of its molecular mechanisms is therefore of great potential significance for the development of therapeutics (5).

Autophagy proceeds through the steps of phagophore initiation, expansion, closure, and lysosomal fusion (6–9) These steps are coordinated by a series of core complexes, whose structures and biochemical interactions have been worked out in increasing detail (10). These include the ULK1 complex (ULK1C), the class III phosphatidylinositol 3-kinase complex I (PI3KC3-C1), the phosphatidylinositol 3-phosphate (PI3P)-binding WD40 interacting with phosphoinositide (WIPI) proteins, the ubiquitin-like ATG8 proteins and their conjugation system, and the lipid transporter and scramblase system consisting of ATG2 and ATG9. Here, we focus on the initiation step and the role of PI3KC3-C1 and the WIPIs.

PI3KC3-C1 consists of one copy each of the PI 3-kinase itself, vacuolar protein sorting 34 (VPS34), the GTP-binding regulatory pseudokinase VPS15, and the coiled-coil regulatory subunits BECN1 and ATG14 (11, 12) (Fig. 1A). PI3KC3-C1 is specialized for autophagy and is uniquely defined by the presence of the ATG14 subunit (13). Its sister complex, PI3KC3-C2, replaces ATG14 with UVRAG, and is responsible for PI3P production in early endosomes as they mature on the endolysosomal pathway. ATG14 is profoundly important to autophagy initiation. As one of the subunits of the core complexes, ATG14 is uniquely dedicated to autophagy and confers autophagic specificity on PI3KC3-C1 by promoting the formation of a PI3KC3-C1 supercomplex with the ULK1 complex (14) and by binding to the ATG8 protein GABARAP (15). Here, we will demonstrate another specialized autophagic role for ATG14.

**Figure 1.**
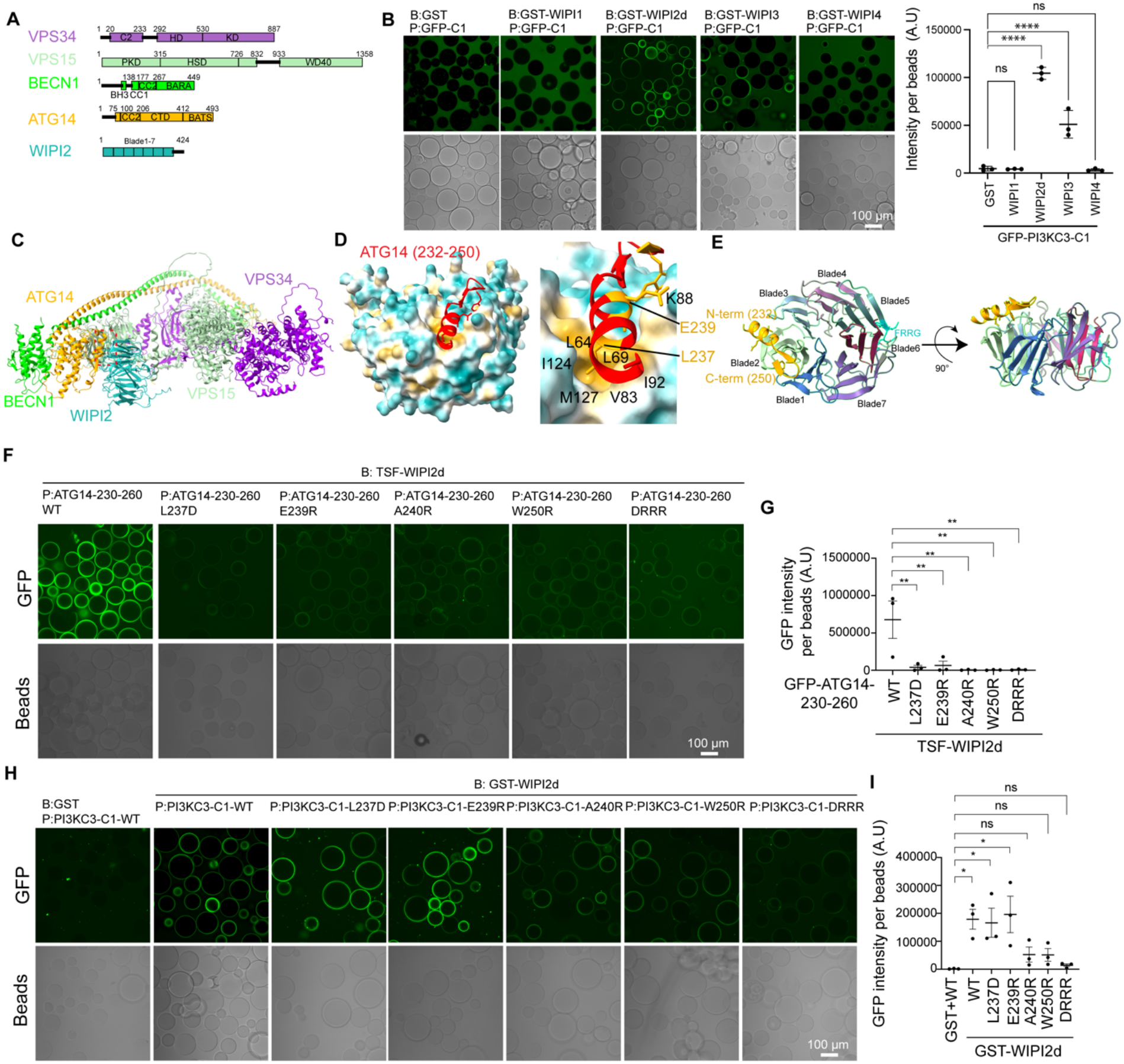
WIPI2d binds to PI3KC3-C1 via ATG14. **(A)** Schematic of VPS34, VPS15, BECN1, ATG14, and WIPI2. **(B)** Bead-binding assay. Glutathione beads coated with GST, GST-WIPI1, GST-WIPI2d, GST-WIPI3 or GST-WIPI4 (B, bait) were incubated with GFP tagged PI3KC3-C1 (P, prey) and imaged by confocal microscopy (top) and brightfield (bottom). Scale bar, 100 µm. Quantification of C1 fluorescence intensity per bead in (B) is shown at right. Mean ± SEM; n = 3 independent experiments. One-way ANOVA with Dunnett’s multiple comparisons test against GST; ****P < 0.0001; ns, not significant. **(C)** Structural model of the PI3KC3-C1-WIPI2d complex predicted using AlphaFold 3. **(D)** AlphaFold model of the WIPI2d–ATG14 (232–250) complex. WIPI2d is shown as a molecular surface colored by lipophilicity, from hydrophilic (dark cyan) to hydrophobic (goldenrod). The ATG14 peptide (residues 232–250) is shown as a red ribbon. The close-up on the right shows the interface. **(E)** Cartoon of the same model with each WIPI2d β-propeller blade in a different color (Blades 1– 7). ATG14 (232–250) is shown in gold, and its N terminus (232) and C terminus (250) are labeled. The PI3P-binding FRRG motif is shown in cyan. The right-hand view is the left view rotated 90° about the horizontal axis. ATG14 binds at blades 2–3; **(F)** Bead-binding assay of TSF-WIPI2d beads with ATG14(230–260) WT or mutants. Scale bar, 100 µm. **(G)** Quantification of GFP intensity per bead in (F). Mean ± SEM; n = 3 independent experiments, One-way ANOVA with Dunnett’s multiple comparisons test compared with WT. **(H)** GST beads binding assay confirmed the strong and specific binding between WIPI2d with PI3KC3-C1 complex via ATG14-L237, E239, A240 and W250. All scale bars equal 100 µm. **(I)** Quantification analysis of GST beads binding assay, statistics: One-way ANOVA + Dunnett’s multiple comparisons test. Mean ± SEM; n = 3 independent experiments. A.U represents arbitrary units. *P < 0.05, **P < 0.01, ****P < 0.0001 and ns: not significant.

The PI3P generated by PI3KC3-C1 is essential for the completion of the initiation step and for the subsequent downstream steps in phagophore expansion. PI3P recruits the WIPIs WIPI1, WIPI2, WIPI3 (WDR45B), and WIPI4 (WDR45). WIPIs are seven-bladed β-propellers that each bind two molecules of PI3P (or PI(3,5)P_2_) via an FRRG motif. WIPIs augment their affinity for membranes with a membrane-inserting hydrophobic loop projecting from blade 6 and adjacent to the PI3P-binding site (16–20), which positions them for the recruitment of autophagy proteins (21). Once docked onto autophagic membranes, WIPIs serve as versatile scaffolds to recruit many of the downstream factors that drive phagophore expansion, with the most famous example the recruitment of the ATG16L1 E3 ligase for ATG8 proteins by WIPI2 (22, 23). WIPI2 is ubiquitously expressed and nearly essential for autophagy (24). WIPI2 can also contribute as an alternative initiation point, kicking off the hypoxia-induced mitophagy cascade mediated by BNIP3/NIX (19, 25). WIPI2 has been implicated in promoting positive feedback in autophagy initiation itself, by enhancing the recruitment of the ULK1C (19) and the PI3KC3-C1 complex (26). Here, we look more closely into the structural basis for WIPI2 activation of PI3KC3-C1.

There are several examples of signal amplification by mutual reinforcement of transient interactions and positive feedback loops in autophagy initiation, most notably the ULK1C and PI3KC3-C1 pair. PI3P-recruited WIPI family proteins, in particular WIPI2/3, stabilize ULK1C on membranes via its ATG13 subunit (14, 19, 20, 25). A PI3KC3-C1-GABARAP feed-forward loop was shown to contribute to signal amplification in autophagy (15, 27). In one of the early examples, a positive feedback loop between PI3KC3-C1 and WIPI2 was demonstrated at the biochemical level (26), but the structural details and evidence for function in cells were left unresolved.

Here, guided by AlphaFold structure prediction (28), we identified a direct interaction between PI3KC3-C1 and WIPI2d mediated by residues 232–250 of ATG14. We showed that WIPI2d forms a stable complex with PI3KC3-C1 on membranes and promotes its membrane engagement. Using both *in vitro* reconstitution and cell-based assays, we found that disrupting this interaction breaks the positive feedback loop between PI3KC3-C1 and WIPI2 recruitment, thereby reducing PI3P generation. Taking advantage of the structure-based mutations, we show that breaking the loop impairs both starvation-induced autophagy and two forms of mitophagy, confirming the physiological relevance of the positive feedback mechanism.

## Results

### WIPI2 binds to PI3KC3-C1 via ATG14

In the course of an *in vitro* reconstitution of autophagy initiation, we and the Martens laboratory previously demonstrated the existence of a positive feedback loop wherein PI3KC3-C1-produced PI3P recruits WIPI2, which increases the membrane recruitment and activity of PI3KC3-C1, and in turn generates more PI3P and further increases WIPI2 recruitment (26). Here, we compared the binding of PI3KC3-C1 to WIPI1-4. We found that PI3KC3-C1 preferentially binds to WIPI2, weakly binds to WIPI3, and has negligible binding to WIPI1 and WIPI4 in a bead binding assay (Fig. 1B). We then modeled the structure of the PI3KC3-C1-WIPI2d complex by AlphaFold 3 (AF3; Fig. 1A, 1C). Six splice variants of WIPI2 are known, with sequence variations at the N- and C-termini that do not affect most of the core structural elements. WIPI2d has typically been the isoform chosen for structural and biochemical studies. The residues discussed here are present in all WIPI2 isoforms; residue numbers refer to WIPI2d. We found that WIPI2d engages with PI3KC3-C1 via ATG14 residues 232-250 (Fig. 1D and 1E). In the AF3 model, Leu237 of ATG14 inserts into the hydrophobic pocket formed by Leu64, Leu69, Val83, Ile92, Ile124 and Met127 of blade 2 of WIPI2d (Fig. 1D). The Glu239 side chain of ATG14 forms a predicted salt-bridge with Lys88 of WIPI2d (Fig. 1D). Ala240 of ATG14 packs against a cluster of WIPI2d residues including Ser67, Ser68, and His85 (Fig. S2A and S2B). The indole ring of Trp250 of ATG14 packs against the aliphatic part of the side chain of Lys87 of WIPI2d (Fig. S2A and S2B).

The interface was modeled with moderate confidence (ATG14 core pLDDT ∼65–71; inter-chain PAE 5–11 Å; Fig. S1A and S1B). To assess the robustness of the predicted structure, we generated 100 AF3 models using different random seeds. AF3 consistently predicted the same interface between ATG14 and WIPI2d, in which the ATG14 segment comprising a helix (residues 232–242) followed by a β-hairpin is placed between WIPI2d β-propeller blades 2 and 3 (Fig. S2A). ATG14 A240 and W250 recurrently contacted WIPI2d across the 100 predictions (Fig. S2B). The ATG14 233–251 stretch, predicted to be at the WIPI2d interface, is highly conserved, with A240 and W250 among its most conserved positions (Fig. S2C and S2D). In a key test of its plausibility as the structural basis for PI3KC3-C1 activation, the resulting complex is compatible with the membrane-bound pose (29) of ATG14 within the full PI3KC3-C1 complex (Fig. S2A).

The only difference between the autophagic PI3KC3-C1 and the endolysosomal PI3KC3-C2 is the replacement of ATG14 by UVRAG. Using the in vitro bead binding assay, we found that WIPI2 bound PI3KC3-C2 markedly more weakly than PI3KC3-C1 (Fig. S3A). As a control, we generated 100 AF3 attempts at a prediction of the WIPI2–UVRAG complex (Fig. S3B-S3D), none of which suggested a high-confidence interface. The binding and modeling are thus consistent in finding that the WIPI2 engagement is specific for the autophagic PI3KC3-C1 and depends on interactions with ATG14.

To verify the AlphaFold model, we first tested the binding between ATG14 230-260 with WIPI2d using the bead-binding assay (Fig. 1F), which confirmed that the isolated ATG14 residues 230-260 were competent to bind to WIPI2d. We then introduced the mutations L237D, E239R, A240R, W250R as well as quadruple mutation L237D|E239R|A240R|W250R (hereafter DRRR) in the ATG14-230-260 fragment (Fig. 1F, 1G). Individual mutants decreased and the combined mutation abolished binding between ATG14 and WIPI2d (Fig. 1F, 1G). We then investigated the effect of the ATG14 mutations in the context of the complete PI3KC3-C1 complex by purifying the wild-type complex and complexes containing ATG14 mutations. These mutations did not affect the assembly of PI3KC3-C1 complex (Fig. S1C and S1D), which was expected given their location on the surface of the complex (Fig. 1H and 1I). The ATG14-DRRR mutant showed a nearly complete loss of WIPI2d binding with no evident effect on complex stability.

### MD simulations of WIPI2-PI3KC3-C1 on membranes

To assess the stability of the predicted interface within the full PI3KC3-C1 complex, we superimposed the predicted ATG14 onto our previously determined membrane-bound PI3KC3-C1–Rab1a structure (29). We then ran all-atom (AA) molecular dynamics (MD) simulations of the full complex, including VPS34, VPS15, ATG14, BECN1, Rab1a and WIPI2, on a bilayer mimicking the composition of a phagophore membrane shortly after autophagy initiation (with one-third of PI phosphorylated to PI3P). These simulations show that the predicted WIPI2d-ATG14 interface is stable on the microsecond timescale (Fig. 2A and Movie S1). ATG14 Trp250 engages mainly with WIPI2d Phe86 and Lys87, while ATG14 Ala240 interacts with WIPI2d His85, Ser66, Ser67 and Ser68 through the carbonyl group of its peptide bond. Additional interactions between ATG14 Leu237 and WIPI2d Ile92, and ATG14 Tyr245 and WIPI2d Ser66, further strengthen the interface (Fig. 2B and 2C).

**Figure 2.**
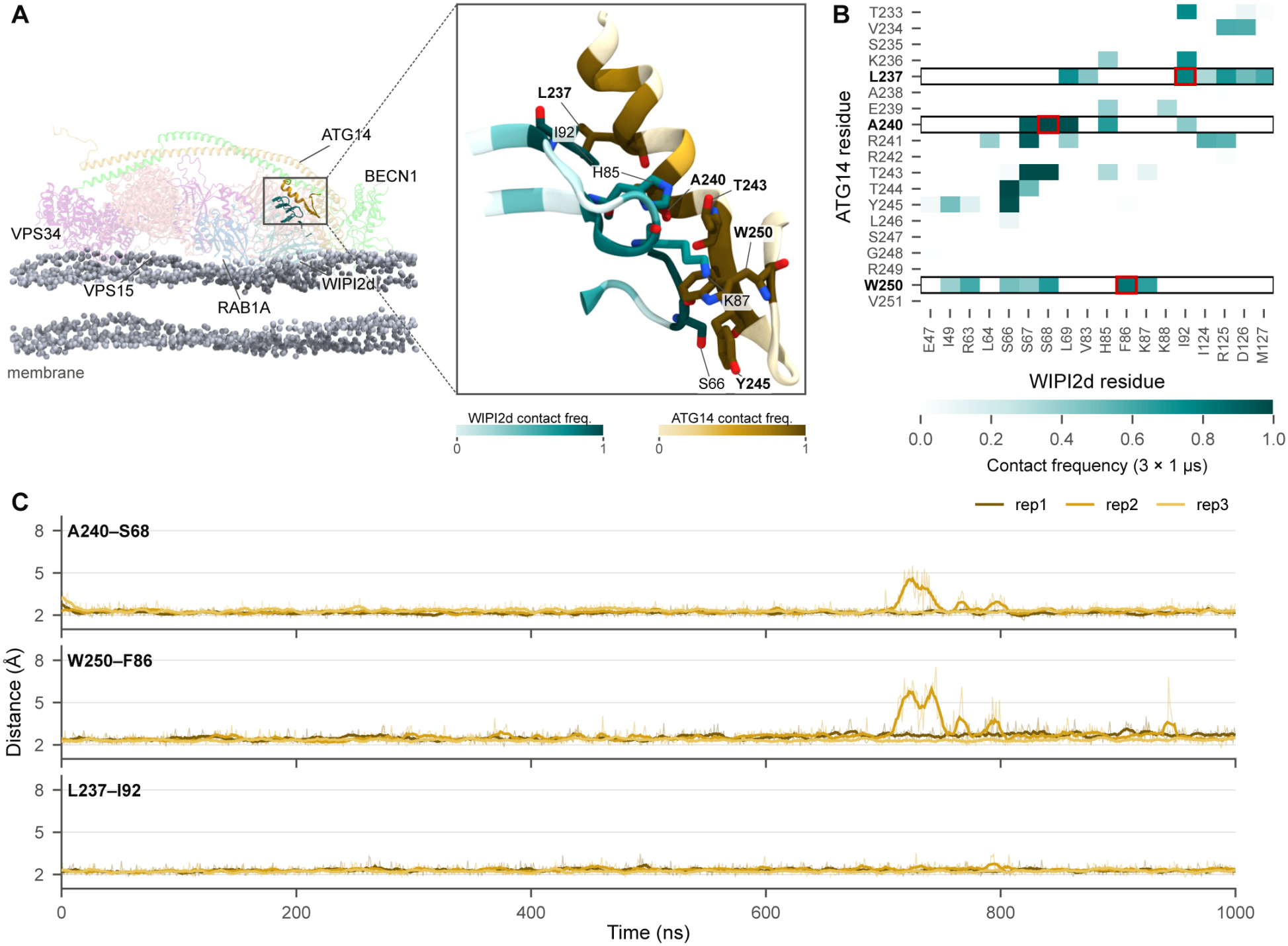
Stability of the predicted ATG14-WIPI2d interface in MD simulations. **(A)** Snapshot of PI3KC3-C1 with Rab1a and WIPI2d on a membrane containing 60% DOPC, 20% DOPE, 5% DOPS, 10% POPI, and 5 % PI3P after a 1 μs-long MD simulation. The ATG14-WIPI2d interface is shown in opaque, the other subunits in transparent. The phosphate groups of lipids are shown as silver spheres. Inset: interface between ATG14 and WIPI2d in the same view as in Fig. 1C, colored by per-residue contact frequency in the simulations (mean of three replicas, each 1µs long). Selected ATG14 and WIPI2d residues are shown as sticks. **(B)** Pairwise contact frequency between ATG14 233–251 and WIPI2d (heavy atoms within 4 Å), averaged over three 1-μs replicas. Red boxes mark the most frequent WIPI2d partners of L237, A240, and W250. **(C)** Time-resolved minimum distance between most frequent contacts: A240–S68, W250–F86 and L237–I92 (red boxes in B) in three independent simulation replicates. Thin lines show the values at 1-ns resolution; thick lines show the 10-ns running average.

In our simulations, WIPI2d engaged membrane lipids primarily through two well-characterized sites: the 6CD loop and the FRRG motif (Fig. 3). Residues near the FRRG motif, particularly R229, interact strongly with POPI and PI3P. The PI3KC3-C1 complex was further anchored to the membrane through the N-terminal myristate of VPS15, the two geranylgeranyl groups at the C-terminus of Rab1a, the aromatic finger of BECN1, and the kα12 helix of the catalytic subunit VPS34 (Fig. 3B). A basic patch near the VPS34 kinase domain, comprising Lys557, Arg561, Arg566, Lys567, Lys568, Arg572, and Lys613, interacted strongly with PI3P in the membrane (Fig. 3B and 3C).

**Figure 3.**
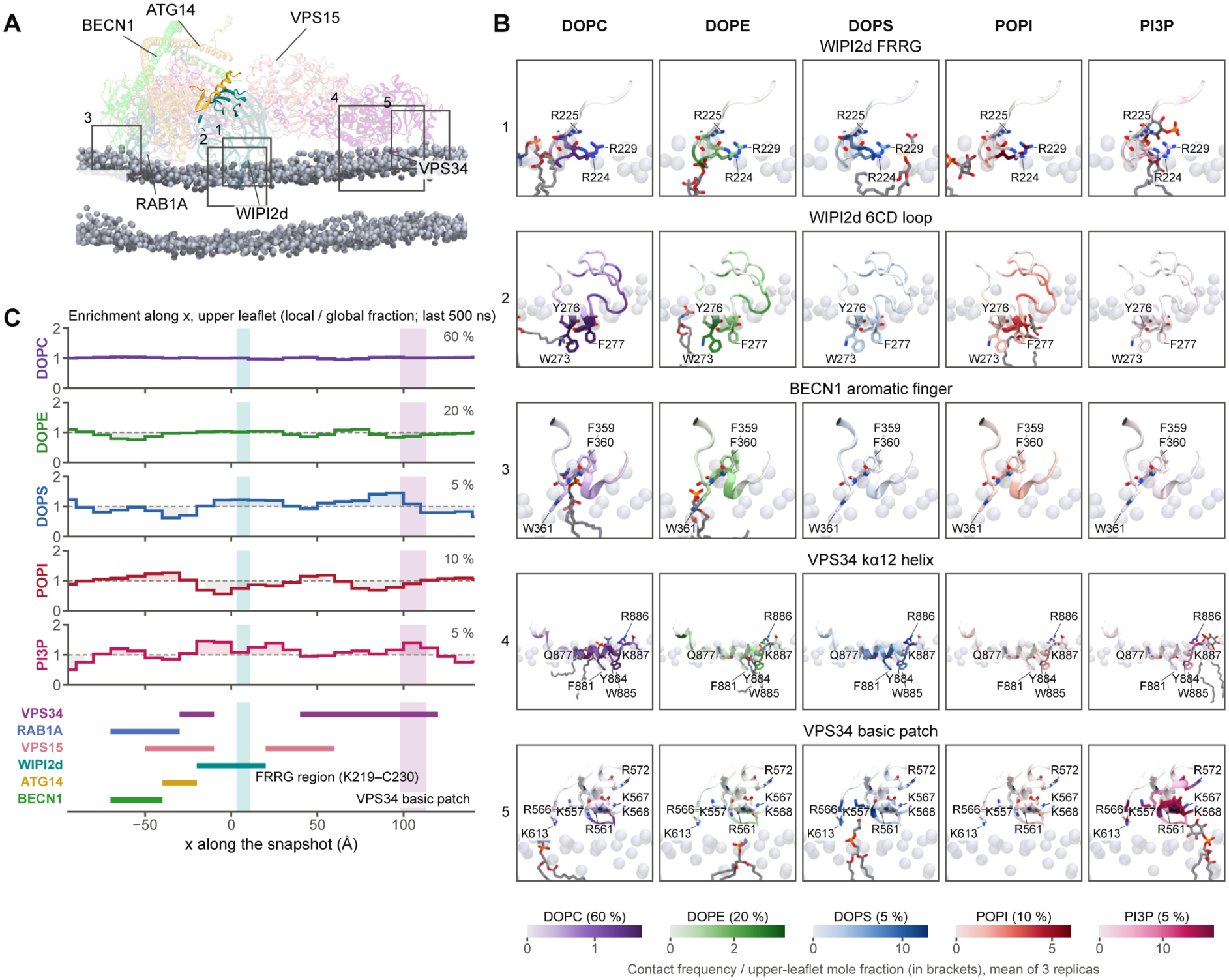
Membrane contacts in simulations of the PI3KC3-C1–WIPI2d complex in a phagophore-like membrane. **(A)** Full complex after a 1 μs-long MD simulation viewed from the WIPI2d side, on a membrane containing 60% DOPC, 20% DOPE, 5% DOPS, 10% POPI, and 5 % PI3P. Phosphate groups of lipids are shown as silver spheres. Boxes 1–5 mark the membrane-anchoring regions enlarged in (B). **(B)** Zoom-ins of five different membrane anchoring regions, colored by contact frequency with different lipids (one per column, five columns in total) divided by their lipid mole fraction. Contacts were defined as a distance of less than 4 Å between heavy atoms, mean values of three independent replicates are shown. Lipids in contact with any residue of the given region in at least 30% of a simulation trajectory are drawn as licorice (C grey, O red, N blue, P orange). **(C)** Top: Local fraction of each lipid type divided by its overall fraction in the upper leaflet, along the horizontal axis of the snapshot in A. Each profile is computed from the last 500 ns of three independent simulation replicates, after superposing every frame in the membrane plane onto the frame shown in snapshot A. Percentages give the mole fractions of each lipid in the membrane. Shaded bands mark the WIPI2d FRRG region (K219–C230, cyan) and the VPS34 basic patch (K557, R561, R566, K567, K568, R572, K613; purple). Bottom: footprint of different subunits of the complex along the x axis in A. Lines indicate the ranges where each subunit has heavy atoms within 15 Å of the upper-leaflet phosphate plane in ≥ 50% of frames.

To assess the effect of PI3P on complex stability and membrane anchoring, we performed additional simulations in a membrane lacking PI3P (60% DOPC, 20% DOPE, 5% DOPS and 15% POPI). In the absence of WIPI2d and PI3P, the PI3KC3-C1 complex remained stably bound to the membrane (Fig. S4), consistent with an initial docking step that precedes PI3P production and WIPI2d recruitment. In simulations that included WIPI2d but lacked PI3P, the main anchoring points of the complex were retained, but the FRRG region and the VPS34 basic patch interacted less tightly with the membrane (Fig. S5). Despite the weakened WIPI2-binding to the membrane in the absence of PI3P, the WIPI2-ATG14 complex persists in a pose that stabilizes the previously established membrane docking of PI3KC3-C1 and retains the known membrane docking pose of WIPI2 (16, 18, 20). These findings are consistent with a model in which WIPI2 strengthens but is not strictly required for productive PI3KC3-C1 membrane engagement.

### ATG14 mutation disrupts the positive feedback loop

Using an *in vitro* GUV assay (59.9% DOPC, 12% DOPE, 10% DOPS, 18% Liver PI and 0.1% Atto-647N DOPE) of PI3KC3 (GFP-ATG14) recruitment and activity based on an mCherry-FYVE probe for PI3P, we found that the DRRR mutant showed, indistinguishably within error, as much recruitment and PI3P production as wild-type in the absence of WIPI2 (Fig. S6A and S6B). In an orthogonal assay, we measured ATP consumption by PI3KC3-C1 using SUVs containing 20% PI (40% DOPC, 20% DOPE, 20% DOPS, and 20% liver PI) as substrate. Again, the DRRR mutation had no effect on kinase activity in the absence of WIPI2d (Fig. S6C). Having established as a baseline that DRRR is non-perturbing in the absence of WIPI2, we carried out additional GUV assays (59.9% DOPC, 20% DOPE, 10% DOPS, 10% Liver PI, and 0.1% Atto-647N DOPE) in the presence of WIPI2d-mCherry (Fig. 4A). In the absence of PI3KC3-C1, the WIPI2d signal on the membrane was weak, as expected given that PI3P was omitted from the GUV lipid mixture. When both PI3KC3-C1 and WIPI2d were present, both channels mutually and dramatically increased in intensity (Fig. 4A and 4B), consistent with the known positive feedback loop (26). However, this mutually reinforcing behavior was largely abolished by the ATG14-DRRR mutation (Fig. 4A and 4B). Since it was established that the inherent PI3P generation and membrane binding capacity of the ATG14-DRRR PI3KC3-C1 is not compromised (Fig. S6), the reduction in mutually enhanced recruitment by ATG14-DRRR is most simply explained by the loss of WIPI2d:ATG14 binding in the mutant.

**Figure 4.**
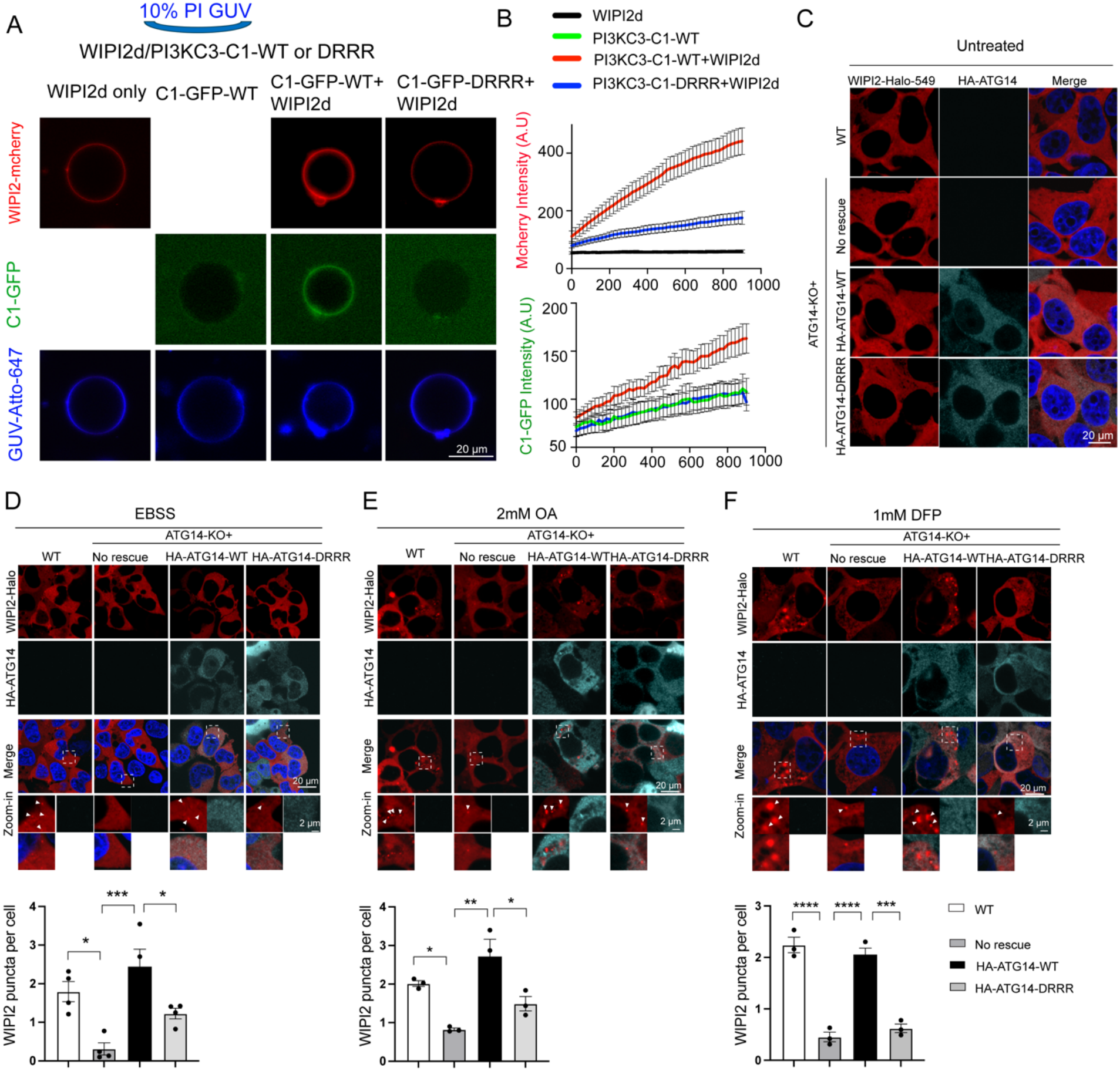
ATG14-DRRR mutant disrupts the positive feedback loop of PI3KC3-C1 with WIPI2d. **(A)** Confocal images of Atto-647-labeled GUVs (59.9% DOPC, 20% DOPE, 10% DOPS, 10% Liver PI and 0.1% Atto 647N DOPE) incubated with WIPI2d-mCherry, PI3KC3-C1-GFP-WT, or WIPI2d-mCherry plus PI3KC3-C1-GFP-WT or PI3KC3-C1-GFP-DRRR (ATG14 L237D/E239R/A240R/W250R). Scale bar, 20 µm. **(B)** Time course of WIPI2d-mCherry and PI3KC3-C1-GFP intensity on GUV membranes. Mean ± SEM of individual GUVs pooled from three independent experiments, each with a separate GUV preparation: 28 GUVs for WIPI2d-mCherry, 44 for PI3KC3-C1-GFP WT, 61 for PI3KC3-C1-GFP WT + WIPI2d-mCherry, and 73 for PI3KC3-C1-GFP DRRR + WIPI2d-mCherry. No statistical test was applied. **(C)** Representative images of untreated WT and ATG14-KO cells expressing WIPI2-Halo (labeled with JF549), either unrescued or rescued with HA-ATG14-WT or HA-ATG14-DRRR. HA-ATG14, cyan; DAPI, blue. Scale bar, 20 µm. **(D, E and F)** Control and ATG14-KO cells expressing WIPI2-Halo were left unrescued or rescued with HA-ATG14-WT or -DRRR. They were then treated with EBSS (D), 2 mM OA (E) or 1 mM DFP (F), and stained for Halo (red), HA (cyan) and DAPI (blue). White arrowheads indicate the WIPI2 puncta. Scale bars, 20 µm (main panels) and 2 µm (zoom-ins). Bar graphs show WIPI2 puncta per cell. Each dot is one independent experiment; mean ± SEM. *P < 0.05, **P < 0.01, ***P < 0.001, ****P < 0.0001.

### ATG14 mutation disrupts WIPI2 puncta formation

To validate the in vitro assay results in a cell model, we generated stable cell lines co-expressing WIPI2-Halo and HA-ATG14-WT or HA-ATG14-DRRR in ATG14-KO HEK293 cells (Fig. 4C). Expressing the ATG14-DRRR mutant did not alter the WIPI2 subcellular localization in basal conditions (Fig. 4C). In EBSS-induced bulk autophagy, WIPI2 formed puncta in control cells, consistent with an increase in PI3P levels (30). ATG14 knockout largely abolished puncta formation, and re-expression of wild-type ATG14, but not the DRRR mutant, rescued this phenotype (Fig. 4D). To explore the role of the positive feedback mechanism in PINK1-Parkin dependent mitophagy, we transiently transfected Parkin into ATG14 KO HEK293 cells and the parental HEK293 line (hereafter WT), and induced mitophagy with oligomycin and antimycin A (OA). We could detect an OA-induced increase in WIPI2 puncta in control cells, while ATG14-KO largely abolished WIPI2 puncta formation. Re-expression of wild-type ATG14, but not the DRRR mutant, rescued the OA-induced formation of WIPI2 puncta (Fig. 4E). We also used the iron chelator deferiprone (DFP), which mimics hypoxia and induces HIF1-dependent transcription of the mitophagy receptors BNIP3 and NIX (also known as BNIP3L) and ULK1-dependent mitophagy (31, 32). Following 24 hours of DFP treatment, WIPI2 puncta occurred in control cells but not ATG14-KO cells. As seen with OA, expression of ATG14-WT but not ATG14-DRRR rescued WIPI2 puncta formation (Fig. 4F).

### PI3KC3-C1-WIPI2 positive feedback loop in autophagy and mitophagy

Having established that the ATG14-WIPI2 interaction exists in cells under autophagy and mitophagy-inducing conditions, we sought to test the role of the PI3KC3-C1-WIPI2 positive feedback loop in autophagy and mitophagy flux. We generated the Halo-LC3 as well as Su9-Halo-GFP stable cell lines in ATG14-KO cells. Complementation with WT or DRRR ATG14 gave comparable expression levels (Fig. S7A and S7B). To assess autophagic flux, we used the HaloTag-LC3 processing assay (33). In wild-type cells, EBSS starvation induced a time-dependent increase in the free Halo/Halo-LC3 ratio, whereas ATG14-knockout cells showed no induction at either time point, confirming that ATG14 is essential for starvation-induced bulk autophagy. Re-expression of wild-type ATG14 fully restored flux to wild-type levels, whereas the DRRR mutant conferred only partial rescue (Fig. 5A and 5B). In OA-induced, PINK1-Parkin-dependent mitophagy, ATG14-KO almost completely blocked flux. Re-expression of wild-type ATG14 restored it, whereas the DRRR mutant did so only partially (Fig. 5C and 5D). Under DFP treatment we observed the same pattern (Fig. 5E and 5F).

**Figure 5.**
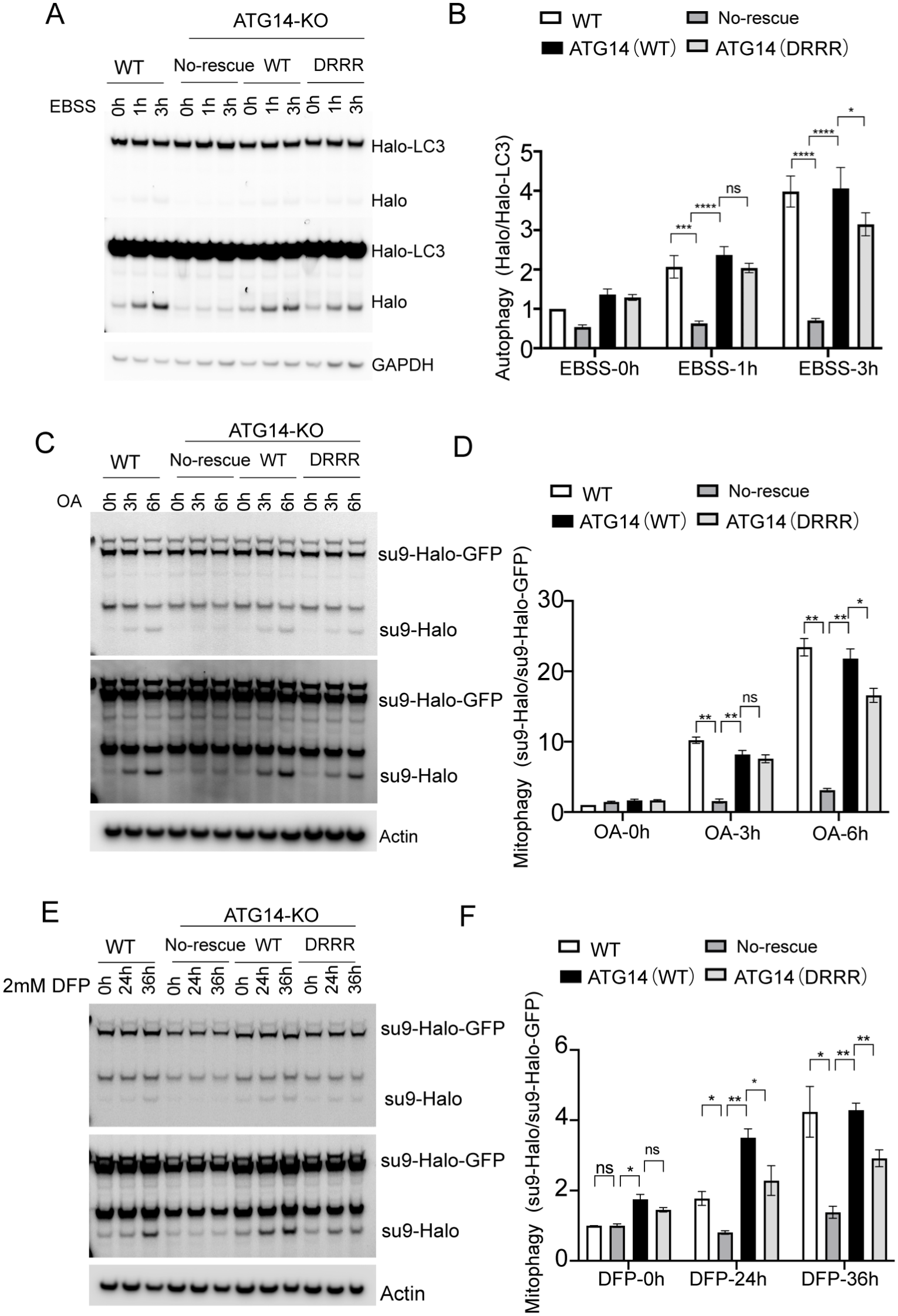
The interaction between ATG14 and WIPI2 is important for autophagy and mitophagy. **(A, B)** ATG14 knockout (KO) cells without rescue or rescued with different versions of HA-tagged ATG14 were incubated with 100 nM Halo ligand for 30 min. After this, cells were treated with EBSS for indicated times before harvest and analyzed by immunoblotting (IB) (A), and the relative ratio of the cleaved Halo band was quantified (B), n=6 biological replicates. **(C, D)** ATG14 knockout (KO) cells without rescue or rescued with different versions of HA-tagged ATG14 were incubated with 100 nM Halo ligand for 30 min. After this, cells were treated with 2µM Oligomycin and antimycin A (OA) for indicated times before harvest and analyzed by immunoblotting (IB) (C), and the relative ratio of the cleaved Halo band was quantified (D), n=4 biological replicates. **(E, F)** ATG14 knockout (KO) cells without rescue or rescued with different versions of HA-tagged ATG14 were incubated with 100 nM Halo ligand for 30 min. After this, cells were treated with 1mM freshly made DFP for indicated times before harvest and analyzed by immunoblotting (IB) (E), and the relative ratio of the cleaved Halo band was quantified (F), n=4 biological replicates. mean ± SEM was shown; The statistical significance was determined by two-way ANOVA with Tukey’s multiple comparisons test. P-values are indicated as *P < 0.05, **P < 0.01, ***P < 0.001 and ****P < 0.0001. ns: P > 0.05.

## Discussion

Autophagy commences with the recruitment of the upstream ULK1, PI3KC3-C1, and ATG12-ATG5-ATG16L1 complexes (11, 34, 35), but the recruitment of a few copies of these complexes to membranes is not enough, by itself, to trigger autophagy. Productive autophagy events require the accumulation of tens of copies or more of these molecules. An increasingly popular model is that mutually reinforcing positive feedback loops connect these complexes to build higher stoichiometries and drive productive autophagy events (10, 15, 20, 36, 37). One of the early examples of this mechanism was the self-reinforcing loop connecting the PI3P sensor WIPI2 to the recruitment and increased activity of PI3KC3-C1 (26). The 2020 study demonstrated this PI3KC3-C1-WIPI2 positive feedback mechanism at the biochemical level, but lacked structural details, and it was not possible at the time to demonstrate that the mechanism operated in cells. Here, we were able to generate a structural model using AF3 predictions and validate the model through MD simulations and biochemical assays of binding, membrane recruitment, and enzyme activation in vitro. Having established the structural determinants, the cellular function could be tested. Mutational elimination of the interaction sharply reduced WIPI2 recruitment and had more moderate but still significant effects on flux for starvation-induced autophagy, PINK1/Parkin-dependent mitophagy, and BNIP3/NIX-dependent mitophagy. It seems likely that flux is not eliminated completely because multiple positive feedback loops operate simultaneously, with other loops likely compensating for loss of the PI3KC3-C1-WIPI2 mechanism.

WIPI2 has long been understood to be a central player in autophagy initiation as the main link between PI3P production by PI3KC3-C1 and ATG8 lipidation by the ATG12-ATG5-ATG16L1 complex (21). More recently, WIPI2 has acquired new roles as the core autophagy factor directly recruited by BNIP3 and NIX in mitophagy (19, 25) and as a contributor to positive feedback in the PI3KC3-C1-ULK1C circuit (20). The structural modeling shows that the ATG14 binding site between blades 2 and 3 of WIPI2 overlaps that of ATG16L1 and NIX (Fig. S8). This raises the question as to whether competition between different partners could become rate-limiting for autophagy initiation. WIPI2 is more abundant than any of its partners, at ∼9.0 × 10⁴ copies per HEK 293 cell (38). This exceeds ATG14 (∼6.9 × 10³) by roughly 13-fold and NIX (∼2.6 × 10³) by about 35-fold. The WIPI2 number exceeds that of ATG16L1 (∼7.2 × 10⁴) by a smaller margin. ATG12-ATG5-ATG16L1 is activated subsequent to the initial activation of PI3KC3-C1, which suggests ATG16L1 could begin to displace ATG14 as autophagy progresses (22). At any rate, the combined copy number of the known blade 2-3 site binding partners (∼8.2 × 10⁴) does not exceed that of WIPI2.

The multipoint and multistep engagement of PI3KC3-C1 on the membrane is a central event in autophagy initiation (29, 39). Membrane recruitment of PI3KC3-C1 is initiated by the small GTPase Rab1a, which is anchored to the membrane through its two C-terminal geranylgeranyl groups. GTP-bound Rab1a recruits and activates PI3KC3-C1 by binding at the interface between the VPS34 C2 domain and the VPS15 WD40 domain (29, 40). Once recruited, the complex is further anchored to the membrane through multiple contacts, including the N-terminal myristate of VPS15, the aromatic finger of BECN1, and the kα12 helix of VPS34 (29). The MD simulations in this study were intended mainly to understand the effects of WIPI2 engagement on PI3KC3-C1 membrane docking, but they also showed that PI3P has effects of its own directly on PI3KC3-C1. A basic patch near the VPS34 kinase domain was found to consistently interact with PI3P in the membrane (Fig. 3B and 3C). In this study, we built on what was already known about roles of Rab1a, ATG14, BECN1, VPS15, and VPS34 in membrane attachment (11, 15, 29, 40). In addition to these many known attachment points, we found that WIPI2 binding to PI3KC3-C1 via ATG14 leads to stable docking consistent with the poses known for both of them separately.

Most of the subunits of autophagy initiation complexes have other functions in cells distinct from autophagy, with many roles in pathways such as endosome maturation, conjugation of ATG8s to single membranes (CASM), secretion, and beyond. ATG14 is one of a handful of components that are highly specialized for autophagy. ATG14 contains multiple autophagy-unique interfaces and motifs. The zinc-binding N-terminus of ATG14, which co-folds with the corresponding region of BECN1, forms part of the interface with FIP200 in the PI3KC3-C1:ULK1C supercomplex (14). The BECN1-ATG14 co-fold zinc domain comprises part of the binding site for the MIT domain of the autophagy-specific protein NRBF2, sometimes considered the fifth subunit of PI3KC3-C1 (41–44). ATG14 contains functional GABARAP-binding LIR motifs in both its N- and C-terminus (15, 27). ATG14 also acts negatively: it alters the structure of the BECN1 BARA domain such that interaction with the PI3KC3-C2 inhibitor Rubicon is prevented (45). ATG14 also displaces the UVRAG subunit of PI3KC3-C2 such that the endosomal marker Rab5 does not bind (46).

Many of the interactions driving the different feedback loops have been visualized by cryo-EM. One exception is the GABARAP molecule bound to the flexible C-terminal LIR of ATG14, which has so far escaped visualization (15). WIPI2 engages with the 232-250 loop that projects from the BARA-like domain of ATG14. This loop is disordered in high-resolution structures of PI3KC3-C1 (15, 29, 45), likely explaining why it has not been amenable to experimental cryo-EM visualization. The flexible nature of the linkage may in fact be a feature that facilitates binding in a geometry that is already constrained by several fixed attachment points.

Together, our findings uncover the molecular basis of a positive feedback loop between PI3KC3-C1 and WIPI2d, shedding light on how these two factors cooperate to drive autophagy initiation. They add to other recent findings to substantiate the role of positive feedback mechanisms in autophagy initiation. They build on other recent insights to highlight the unique contributions of ATG14 to autophagy. Finally, they highlight the multistep nature of PI3KC3-C1 docking to membranes.

## MATERIALS AND METHODS

### Cell culture

Lenti-X 293T cells were obtained from UCB Cell Culture Facility. ATG14 knockout (KO) HEK293T cells and their parental control cells were a generous gift from Jay Debnath, UCSF (47). Cells were grown in DMEM supplemented with 10% fetal bovine serum and 1% penicillin/streptomycin (Life Technologies, 15140122) at 37°C in a humidified 5% CO₂ incubator. All cell lines were tested regularly for mycoplasma contamination.

HEK293F GnTi cells were maintained in FreeStyle™ 293 Expression Medium (Gibco) supplemented with 1% FBS and 1× Antibiotic-Antimycotic (anti-anti). Cells were treated as indicated and maintained at 37 °C in 5% CO₂.

### Plasmids construction

pCAG-VPS34 (#203564), pCAG-VPS15-TSF (#203563), pCAG-BECN1 (#203568), and pCAG-mCherry-ATG14(#203567), pCAG-WIPI2d-TSF (#171419), pCAG-mcherry-WIPI2d-cs-TEV-STREP (178912) pCAG_GST-TEV-WIPI1 (#223798); pCAG_GST-TEV-WIPI3 (#223800); pCAG_GST-TEV-WIPI4 (#223801), pCAG_WIPI2d-TEV-GST (#223799), pCAG-WIPI2dR108E-cs-TEV-STREP (#171835), pCAG-WIPI2dH85E-cs-TEV-STREP (#171831), pCAG-WIPI2dK88E-cs-TEV-STREP (#171832), pCAG-WIPI2dI92E-cs-TEV-STREP (#171833) psPAX2 (#12260), pMRX-IB-pSu9-HaloTag7-mGFP (# 184905), pCMV-VSV-G vectors (# 8454), GST-mCh-FYVE (#192289) and pCAG-mcherry-UVRAG (#260442) were from Addgene. DNA fragments encoding TSF-GFP-ATG14, either wild type or the indicated mutants (L237D, E239R, A240R, W250R and DRRR), were synthesized by Integrated DNA Technologies (IDT) and inserted into the pCAG vector linearized with NheI and XhoI. Fragments encoding ATG14 residues 230–260 (wild type or the indicated mutants), 230–272 and 230–280 were likewise synthesized by IDT and inserted into the pGST2-GFP backbone (Addgene #260446), which had been linearized by PCR with the primers 5′-GTCGACGAGCTCACTAGTCGC-3′ (forward) and 5′-CGCTTCGTCGCTACCGGA-3′ (reverse).

HA-ATG14 (wild type and DRRR) was generated by PCR from pCAG-TSF-ATG14-WT or pCAG-TSF-ATG14-DRRR, respectively, using the primers 5′-CTTCCGGACTCAGATCTCGAGCTCAAGCTTCGATGGCTTCCCCATCTGGA-3′ (forward) and 5′-CAGTTATCTAGATCCGGTGGATCCTCACCTATGGCCTGTGTAGGC-3′ (reverse). The PCR products were inserted into the pBMN backbone linearized with XhoI and BamHI.

DNA fragments encoding Mcherry-WIPI2d-TSF-S67E/S68E/H85E and F86E/K87E were synthesized by Integrated DNA Technologies (IDT) and inserted into the pCAG vector linearized with ClaI and XmaI.

Halo-WIPI2 was constructed by MultiSite Gateway recombination. An entry clone carrying the HaloTag7 open reading frame fused in frame, through a TEV protease–cleavable linker, to the full-length human WIPI2 coding sequence (attL1/attL2) was combined with a 5′-entry clone carrying the human EF-1α promoter (attL4/attR1) and a third-generation self-inactivating lentiviral destination vector (attR4/attR2) in a single LR reaction (Gateway LR Clonase II Plus). The resulting transfer vector expresses an N-terminally HaloTag-tagged WIPI2 from the EF-1α promoter and carries a WPRE and a ΔU3 3′ LTR.

All constructs were verified by Sanger sequencing.

### Protein expression and purification

To purify GFP-PI3KC3-C1 (WT or mutants), pCAG-VPS34, pCAG-VPS15-TSF, pCAG-BECN1, and pCAG-TSF-GFP-ATG14 (WT, L237D, E239R, A240R, W250R or DRRR) were co-transfected into HEK293 GnTi^-^ cells at a 1:1:1:1 mass ratio using the polyethylenimine (PEI) (Polysciences) transfection system. For the mcherry-PI3KC3-C1 complex, the pCAG-TSF-GFP-ATG14 was substituted with pCAG-mcherry-ATG14. For the mcherry-PI3KC3-C2 complex, pCAG-mcherry-UVRAG was used. For GST-PI3KC3-C1, pCAG-VPS34, pCAG-VPS15, pCAG-BECN1, and pCAG-GST-ATG14 were used. GST-WIPI1/2/3/4, TSF-WIPI2d, mcherry-WIPI2d-TSF (WT or mut) were also transfected in GnTi^-^ cells

HEK293 GnTI⁻ cells were grown in suspension and transfected at a density of 2 × 10⁶ cells ml⁻¹ in a 1 L culture, and were harvested 48 h after transfection. Cells were collected by centrifugation at 1,500 × g for 15 min, washed with phosphate-buffered saline (PBS), pelleted again at 500 × g for 10 min in a benchtop centrifuge, flash-frozen in liquid nitrogen and stored at −80 °C.

Pellets were thawed at room temperature and gently resuspended in purification buffer [25 mM 4-(2-hydroxyethyl)piperazine-1-ethanesulfonic acid (HEPES) pH 7.5, 200 mM NaCl, 2 mM MgCl₂ and 10 mM tris(2-carboxyethyl)phosphine (TCEP)] supplemented with one EDTA-free protease-inhibitor tablet (Thermo Scientific). The suspension was transferred to a Pyrex Dounce homogenizer and lysed with 20 strokes. Glycerol and Triton X-100 were then added to final concentrations of 10% (v/v) and 1% (v/v), respectively; the lysate was mixed gently and rocked for 1 h at 4 °C. Insoluble material was removed by centrifugation at 40,000 × g for 60 min at 4 °C, and the supernatant was passed through a 0.22 μm filter (Avantor Sciences) to remove residual aggregates.

The filtrate was then applied to the affinity resin appropriate for the construct. Twin-Strep-tagged proteins were incubated with 2 ml pre-equilibrated Strep-Tactin Sepharose resin (IBA Lifesciences), or GST-tagged proteins with 2 ml pre-equilibrated Glutathione Sepharose 4B resin (Cytiva), in both cases overnight at 4 °C with gentle rotation. The resin was washed with 20 ml purification buffer until no protein was detectable in the flow-through by SDS-PAGE. Bound protein was eluted with 10 ml purification buffer containing either 10 mM desthiobiotin (Strep-Tactin) or 20 mM reduced glutathione, the pH of which had been readjusted to 7.5 with NaOH (Glutathione Sepharose).

Eluates were concentrated and applied to a Superose 6 Increase 10/300 GL column or Superdex 200 Increase 10/300 GL column (Cytiva). Peak fractions were pooled and the protein concentration was determined from the absorbance at 280 nm on a NanoDrop spectrophotometer (Thermo Scientific) using the calculated extinction coefficient. Freshly purified protein was divided into 25 μl aliquots, flash-frozen in liquid nitrogen and stored at −80 °C.

GST-mcherry-FYVE, GST-GFP-ATG14-230-260 (WT or indicated mutants), GST-GFP-ATG14-230-272 and GST-GFP-ATG14-230-280 were expressed and purified from E. coli. Plasmids were transformed into BL21 competent cells, and a single colony was picked and grown in 1 L LB broth.

Cells were harvested by centrifugation at 4,000 × g, washed with phosphate-buffered saline (PBS), spun again at 4,000 × g for 10 min in a tabletop centrifuge, flash-frozen, and stored at −80 °C for later use. Cell pellets were thawed at room temperature and resuspended in purification buffer containing 50 mM 4-(2-Hydroxyethyl)piperazine-1-ethanesulfonic acid (HEPES) pH 7.5, 200 mM NaCl, 2 mM MgCl2,, 2 mM tris(2-carboxyethyl)phosphine (TCEP) and 5% glycerol. An EDTA-Free Protease inhibitor tablet (Thermo Scientific) was added. After sonication (40% power, 2s on, 2s off) for 10min, the lysates were pelleted by centrifugation (40,000 × g for 60 minutes at 4 °C). The supernatant was collected and passed through a 0.22 μm filter (Avantor Sciences) to remove residual aggregates, then mixed with 2 mL pre-washed Glutathione Sepharose 4B (GE Healthcare) at 4°C for 3h. Then, the resin was washed with 150 ml of purification buffer until the post-column flow was free of protein, as confirmed by SDS-PAGE. The bound protein was then eluted with 20 ml of purification buffer containing 50 mM glutathione (pH=7.5). Samples were concentrated and then loaded onto a S200 10/300 column (Cytiva). The running buffer is 50 mM HEPES, 200 mM NaCl, 2 mM MgCl2, 1 mM TCEP. The concentration of the eluted protein samples was measured by Nanodrop (Thermo Scientific). The fresh sample was aliquoted into 100 μl fractions, flash-frozen in liquid nitrogen, and stored at −80 °C until used for other assays.

### Stable cell lines

For lentivirus packaging, Lenti-X 293 cells at 90% confluency were transfected using Mirus LT1 (Mirus Bio, MIR2300) with a plasmid mixture of Halo-LC3B, psPAX2 (Addgene, 12260), and VSVG (Addgene, 8454) in a ratio of 4:3:2. Culture supernatants were collected 48 h post-transfection, clarified through a 0.45 µm syringe filter (Cytiva, 76479-020), and mixed with Lenti-X Concentrator (Takara Bio, 631231) to concentrate the virus and generate high-titer preparations.

To generate retrovirus, Lenti-X 293 cells were co-transfected, using Mirus LT1, with a plasmid mixture of cDNA of interest (pMRX-IB-pSu9-HaloTag7-mGFP (Addgene, 184905), pBMN-HA-ATG14-WT, or pBMN-HA-ATG14-DRRR), GAG/POL (Addgene. 14887), and pCMV-VSV-G vectors (Addgene, 8454) in a ratio of 5:3:1. At 48 h post-transfection, the conditioned medium was collected and passed through a 0.45 µm syringe filter to remove cell debris.

293 and ATG14 knockout (KO) 293 cells were infected with Halo-LC3B lentivirus and selected with 500 ng/ml hygromycin to generate the Halo-LC3B 293 and Halo-LC3B + ATG14 KO 293 stable cell lines. The Halo-LC3B + ATG14 KO 293 cells were then infected twice with pBMN-HA-ATG14-WT or pBMN-HA-ATG14-DRRR retrovirus to establish the Halo-LC3B + ATG14 KO + ATG14-WT 293 and Halo-LC3B + ATG14 KO + ATG14-DRRR 293 stable cell lines.

HEK293 and ATG14 KO 293 cells were infected twice with pMRX-IB-pSu9-HaloTag7-mGFP retrovirus to generate the pSu9-HaloTag7-mGFP 293 and pSu9-HaloTag7-mGFP + ATG14 KO 293 stable cell lines. The pSu9-HaloTag7-mGFP + ATG14 KO 293 cells were then infected twice with pBMN-HA-ATG14-WT or pBMN-HA-ATG14-DRRR retrovirus to establish the pSu9-HaloTag7-mGFP + ATG14 KO + ATG14-WT 293 and pSu9-HaloTag7-mGFP + ATG14 KO + ATG14-DRRR 293 stable cell lines.

Stable expression of Halo-WIPI2 was achieved in 293 and ATG14 KO 293 cells through two rounds of infection with Halo-WIPI2 retrovirus, producing the Halo-WIPI2 293 and Halo-WIPI2 + ATG14 KO 293 lines. The latter were then subjected to two rounds of infection with retrovirus encoding pBMN-HA-ATG14-WT or pBMN-HA-ATG14-DRRR, resulting in the Halo-WIPI2 + ATG14 KO + ATG14-WT 293 and Halo-WIPI2 + ATG14 KO + ATG14-DRRR 293 stable cell lines.

### Immunostaining

After treatment, the indicated 293 stable cell lines were fixed with 4% PFA for 10 min at room temperature, followed by two washes with PBS. Cells were then permeabilized and blocked with 4% BSA and 0.05% saponin (diluted in PBS) for 1 h at room temperature. Next, cells were incubated with anti-HA primary antibody (diluted in blocking buffer) overnight at 4°C. After three washes with 0.05% saponin (diluted in PBS), cells were incubated for 1 h at room temperature with goat anti-rabbit IgG (H+L) highly cross-adsorbed secondary antibody conjugated to Alexa Fluor 647 (Thermo Fisher Scientific, A21245; diluted in blocking buffer). After another three washes with 0.05% saponin (diluted in PBS), nuclei were stained with 0.5 μg/mL DAPI. Finally, cells were washed once with PBS and stored in PBS until imaging. Fluorescence imaging was performed using a 60× objective on a Nikon A1R confocal microscope.

### Halo assay to assess autophagy

The indicated HEK293 stable cell lines (Halo-LC3B, Halo-LC3B + ATG14 KO, Halo-LC3B + ATG14 KO + HA-ATG14-WT, and Halo-LC3B + ATG14 KO + HA-ATG14-DRRR) were plated in 24-well plates at a density of 5 × 10⁴ cells per well. On the following day, the culture medium was refreshed, and 2 h afterwards 100 nM Janelia Fluor 549 HaloTag Ligand was added for 30 min. Cells were then washed twice with PBS and incubated in EBSS for the indicated durations. After the EBSS incubation, whole-cell lysates were then prepared in 2% SDS extraction buffer [50 mM Tris (pH 6.8), 2% SDS, 1% mercaptoethanol, 12.5% glycerol, 0.04% bromophenol blue, supplemented with protease inhibitor cocktail (Roche, 04693132001)] and heated for 15 min at 95 °C. Proteins were separated on 4 to 12% Bis-Tris SDS-PAGE gels (Invitrogen), and in-gel fluorescence of the Halo ligand was detected.

### Su9-Halo assay to assess mitophagy

To assess Parkin-dependent mitophagy, the indicated HEK293 stable cell lines (pSu9-HaloTag7-mGFP, pSu9-HaloTag7-mGFP + ATG14 KO, pSu9-HaloTag7-mGFP + ATG14 KO + HA-ATG14-WT, and pSu9-HaloTag7-mGFP + ATG14 KO + HA-ATG14-DRRR) were plated in 24-well plates and transfected with BFP-Parkin the next day. At 24 h post-transfection, the culture medium was replaced with fresh medium, and 2 h later the cells were labeled with 100 nM Janelia Fluor 549 HaloTag Ligand for 30 min. Cells were then washed twice with PBS and treated with OA for the indicated times. Finally, the cells were collected, and the Halo ligand signal was detected as described above.

DFP-induced mitophagy was analyzed in the indicated HEK293 stable cell lines (pSu9-HaloTag7-mGFP, pSu9-HaloTag7-mGFP + ATG14 KO, pSu9-HaloTag7-mGFP + ATG14 KO + HA-ATG14-WT, and pSu9-HaloTag7-mGFP + ATG14 KO + HA-ATG14-DRRR), which were seeded in 24-well plates. After 24 h, the medium was refreshed, and following an additional 2 h, the cells were incubated with 100 nM Janelia Fluor 549 HaloTag Ligand for 30 min. The cells were rinsed twice with PBS, exposed to DFP for the indicated durations, and harvested. Halo ligand fluorescence was then detected as described above.

### Western blot

Cells were treated, and proteins were extracted as described above. After denaturation at 95°C for 15 min, the lysates were subjected to electrophoresis on NuPAGE 4%-12% Bis-Tris gels (Invitrogen, NP0323BOX). Separated proteins were transferred to membranes (Thermo Fisher Scientific, 88018), which were subsequently incubated with the indicated primary and secondary antibodies. Signals were developed using SuperSignal West Atto Ultimate Sensitivity Chemiluminescent Substrate (Thermo Fisher Scientific, A38556) and captured on a ChemiDoc MP imaging system (Bio-Rad).

### Microscopy-based bead protein-protein interaction assay

For Figure 1H and Figure S3A, GST or GST-WIPI2d (2 µM) was captured on 10 ul of Glutathione Sepharose 4B beads (GE Healthcare) for 5 min at room temperature in assay buffer (25 mM HEPEs pH 7.5, 200mM NaCl, 2mM MgCl2, 1mM TCEP). PI3KC3-C1-GFP (WT or indicated mutants) (for Figure 1H) or PI3KC3-C1-mCherry, PI3KC3-C2-mCherry (for Figure S3A) were then added and incubated for 30 min at room temperature. Reactions were diluted with 100 ul assay buffer and then transferred to a Lab-Tek eight-well chamber and imaged on a Nikon A1 microscope. Fields of view were chosen at random, and each replicate was imaged at a single time point.

For Figure 1B, GST, GST-WIPI1, GST-WIPI2d, GST-WIPI3 & GST-WIPI4 (2uM) were bound to 10 ul of Glutathione Sepharose 4B beads (GE Healthcare) for 5 min at room temperature in reaction buffer (25 mM HEPEs pH 7.5, 200mM NaCl, 2mM MgCl2, 1mM TCEP). PI3KC3-C1-GFP was then added, and the mixtures were incubated for 30 min at room temperature. Reactions were diluted with 100 ul assay buffer and then transferred to a Lab-Tek eight-well chamber and imaged on a Nikon A1 microscope.

For Figure 1F, TSF-WIPI2d was bound to 10ul Strep-Tactin Sepharose resin (IBA Lifesciences) for 5min at room temperature in the same assay buffer above. Then GFP-ATG14-230-260-WT or mutants, GFP-ATG14-230-272, or GFP-ATG14-230-280 were added and incubated for 30 min. Reactions were diluted with 100 ul assay buffer and then transferred to a Lab-Tek eight-well chamber and imaged on a Nikon A1 microscope. Fields of view were chosen at random, and each replicate was imaged at a single time point.

### GUV reconstitution and swelling

GUVs were prepared by hydrogel-assisted swelling similarly to as described in Chang et al, 2021 (48). 100 μL of 5% (w/w) polyvinyl alcohol (PVA) with a molecular weight of 145,000 (Millipore) was coated onto a coverslip of 25 mm diameter that was cleaned sequentially with methanol, ethanol, and diH2O. The coated coverslip was placed in a heating incubator at 60°C to dry the PVA film for at least 30 minutes. For GUV experiments, a lipid mixture with a molar composition of 59.9% 18:1 dioleoylphosphatidylcholine (DOPC), 20% 18:1 dioleoylphosphatidylethanolamine (DOPE), 10% 18:1 dioleoylphosphatidylserine (DOPS), 10% Liver PI and 0.1% Atto647-DOPE in chloroform at 1 mM concentration was spread uniformly onto the PVA film at a final lipid quantity of 50 nmol. The lipid-coated coverslip was then placed under vacuum overnight to evaporate residual chloroform. A 100 μL 400 mM sucrose solution (416 mOsm) was used for swelling at room temperature for 1 hour, and the GUVs were then harvested and used within 8 hours.

### GUV experiments

GUV experiments were conducted at room temperature in a LabTek 8 well glass observation chamber. First the chamber was passivated with 10 mg/mL BSA for 1 hour and then washed 3 times with a buffer containing 25 mM HEPES, 200 mM NaCl, 2 mM MgCl2, 1 mM TCEP. Reactions were prepared using 10 μL GUVs with or without PI3KC3-C1 (WT or DRRR) and mcherry-2xFYVE or mcherry WIPI2d, with three technical replicates. Images were acquired using a Nikon A1 confocal microscope under a 60× oil objective. The fluorescence intensity was measured using a consistent laser power between technical replicates. Final signals were analyzed using Fiji. A line was drawn for every GUV with clear boundary and without aggregation. Final statistics and curve graph were analyzed using Prism 10.

### SUV production and ADP-Glo assay

Liposomes were prepared by first drying overnight and rehydrating 0.43 mg of lipids (40% DOPC, 20%DOPE, 20% DOPS, and 20% Liver PI) with 860 μL of buffer containing 25 mM HEPES (pH 7.5), 200 mM NaCl, 2 mM MgCl_2_ and 2 mM TCEP on ice, resulting in a final concentration of 0.6 mM total lipid (0.5 mg/mL). The lipid suspension was vortexed for 5 minutes and subjected to 10 freeze-thaw cycles. The rehydrated lipids were then extruded 21 times through a 50 nm polycarbonate membrane using a mini extruder, producing 50 nm SUVs.

The lipid kinase assay was carried out using ADP-Glo Kinase Assay (Promega). Freshly purified PI3KC3-C1 (WT or DRRR mut) was pre-incubated with SUVs in the reaction buffer (50 mM HEPES pH 7.5, 200 mM NaCl, 2 mM MnCl2, 2mM TCEP). The reaction was initiated by adding 2ul ATP (250 mM), and incubated at room temperature for indicated time. Control reactions without ATP or SUV were set up for all proteins. An ATP-depletion reagent was added to terminate the lipid kinase reaction, deplete the remaining ATP, leaving only ADP. Then a kinase detection reagent was added to convert ADP to ATP, which is used in a coupled luciferase reaction. The luminescent output was measured with a GloMax-Multi detection system (Promega).

### Antibody and reagents

Primary antibodies used were as follows: Mouse anti-GAPDH (Abcam, ab8245, 1:5000 for WB). Rabbit anti-ATG14 (CST, 5504, 1:1000 for WB), Rabbit anti-HA (CST, 3724, 1:200 for IF), Beta Actin Monoclonal antibody (Proteintech, 66009-1-Ig, 1:5000 for WB). Secondary antibodies used were as follows: goat anti-Rabbit IgG (H+L) HRP conjugate and goat anti-mouse IgG (H+L) HRP conjugate were purchased from Thermo Scientific (#31460, #31430 respectively, 1:5,000 for WB). Goat anti-Rabbit IgG (H+L) Cross-Adsorbed Secondary Antibody, Alexa Fluor™ 647 (Thermo, A-21244, 1:1000 for IF).

Janelia Fluor® 549 HaloTag® Ligand (Promega, GA1110), 3-Hydroxy-1,2-dimethyl-4(1H)-pyridone (DFP) (Sigma 379409), Earle’s Balanced Salt Solution (EBSS, Gibco 14155).

### Structure prediction and analysis

The structural models of PI3KC3-C1 (contains VPS34, VPS15, BECN1 and ATG14) and WIPI2d in Fig. 1 were predicted using the AlphaFold Server, consistent the cryo-EM structure of PI3KC3-C1 (29) and x-ray structure of WIPI2d (23). The structures were analyzed and visualized in UCSF ChimeraX (49).

Complexes of human WIPI2d (residues 1-362) with full-length ATG14 (1-492) or full-length UVRAG (1-699) were predicted with AlphaFold 3 (50) on the AlphaFold Server with templates enabled, using 20 random seeds and 5 samples per seed (100 models per complex). For every model we extracted the interface predicted TM-score (ipTM), per-residue pLDDT and the predicted aligned error (PAE). Residues were considered in contact when any of their heavy atoms were within 4 Å. Interface reproducibility was quantified as the Jaccard index of the WIPI2d interface residue sets for all pairs of models, and interface location as the distance of each model’s interface centroid from the mean ATG14 interface centroid after superposition on the WIPI2d core. Conservation of ATG14 residues 225–258 was computed from the AlphaFold 3 multiple sequence alignment (232 non-redundant homologues, ≤ 90% identity, Henikoff-weighted) and displayed as a sequence logo using the python package Logomaker (51).

### Model of the membrane bound complex

The starting model was built from the model of membrane-bound PI3KC3-C1 with Rab1a (29), containing VPS34 (residues 1–887) with ATP·Mg2+ in the kinase pocket, N-terminally myristoylated VPS15 (2–1358) with GTP·Mg2+, ATG14 (56–415), BECN1 (138–450) and doubly prenylated Rab1a (1–205) bound to GTP·Mg2+. This complex was bound to a membrane containing 60% DOPC, 20% DOPE, 15% POPI and 5% DOPS. The best-ranking AF3 model of the WIPI2d–ATG14 complex was superposed onto ATG14. In the resulting complex, WIPI2d was correctly oriented with respect to the membrane. The membrane-bound complex was solvated with TIP3P water and neutralized with 150 mM NaCl. Protonation states of amino acid side chains were set as predicted by the PROPKA for pH 7.0 (52).

For MD simulations of a more mature phagophore membrane containing 5% PI3P and 10% POPI, one third of the PI molecules was converted into PI3P. For each converted lipid, a PI3P template was superimposed onto the inositol. Chloride ions were removed to keep the system neutral.

### All-atom molecular dynamics simulations

Proteins, lipids and ions were described with the CHARMM36 force field (July 2020 release) with the CHARMM TIP3P water model. PI3P was modelled with the CHARMM36 parameters for POPI13 (net charge −3). Simulations were run with GROMACS2025.2 (53). Bonds involving hydrogen atoms were constrained with LINCS (54). Van der Waals interactions were cut off at 1.2 nm with a force switch from 1.0 nm, and electrostatic interactions were computed with the particle-mesh Ewald method (55) with a 1.2 nm real-space cutoff, a grid spacing of 0.12 nm, and fourth-order interpolation. Neighbor lists were built with the Verlet scheme.

Each system was energy-minimized by steepest descent (at most 50,000 steps) with soft-core non-bonded interactions (λ = 0.01, α = 4, power 2) to remove close contacts resulting from the initial superimposition of the ATG14-WIPI2d model onto membrane-engaged PI3KC3-C1. Equilibration was run for 50 ns in six steps (two NVT steps of 5 ns, then 40 ns in the NPT ensemble), during which position restraints on the protein backbone and side chain heavy atoms were gradually released from 4,000 and 2,000 kJ mol^-1^nm^-2^ to 50 and 0 kJ mol^-1^nm^-2^. During equilibration, temperature was kept at 310 K with the Berendsen thermostat and a coupling constant of 1 ps. Pressure was kept semi-isotropically at 1 bar using a Berendsen barostat with a coupling constant of 5 ps and a compressibility of 4.5× 10^−5^ bar^−1^. Initial velocities were drawn from a Maxwell– Boltzmann distribution at 310 K with a different random seed for each replica, so the three replicas of each system were equilibrated independently. In the PI3P system, the PI3P phosphorus atoms were additionally restrained along the membrane normal (50kJ mol^−1^ nm^−2^) during equilibration.

Three independent unrestrained production simulations of 1 μs were run for each system with a 2 fs timestep. Temperature was kept at 310 K with the velocity-rescaling thermostat (56) and a coupling constant of 0.1 ps. Pressure was maintained at 1 bar semi-isotropic with the Parrinello– Rahman barostat (57) using a coupling constant of 1 ps and compressibility of 4.5 × 10^−5^ bar^−1^. Coordinates were saved every 100 ps.

### Analysis

#### ATG14-WIPI2d interface

For ATG14 Leu237, Ala240 and Trp250, the WIPI2d residue contacted most often was identified, and the minimum distance between the two residues over all atoms, including hydrogens, was computed for every frame. Distances were calculated with the minimum-image convention in MDAnalysis 2.1 (58).

#### Membrane-protein interactions

For each residue of VPS34, BECN1, and WIPI2d, we computed the fraction of frames in which it contacted each lipid type and divided it by that respective lipid mole fraction in the upper leaflet, so that a value of 1.0 corresponds to contacts expected from abundance alone. The membrane surface beneath a given position was defined as the local phosphate plane, the mean height of the upper-leaflet lipid phosphorus atoms within 20 Å laterally, and insertion depths were measured relative to this plane. To obtain lateral lipid distributions, each frame of the last 500 ns of every replica was superposed onto a reference frame in the membrane plane only (rotation about the membrane normal and lateral translation). The phosphorus atoms of upper-leaflet lipids were binned in 10 Å bins along the horizontal axis of the reference view, within the band covered by the protein. Enrichment was expressed as the local fraction of each lipid type divided by its overall fraction in the upper leaflet. A subunit’s membrane footprint was defined as the bins in which it had heavy atoms within 15 Å of the phosphate plane in at least 50 % of frames.

### Visualization and software

Structures were rendered with VMD 1.9.3 (59) and ray-traced with Tachyon (60). Representative frames were chosen as the frame closest to the median of the quantity of interest (for example, the median inserted depth of BECN1 W361). Data were analyzed with Python 3.7 using NumPy (61), SciPy (62), pandas (https://zenodo.org/records/18675244), Biopython (63) and MDAnalysis (58), and plotted with Matplotlib (64).

### Statistics

Representative results of at least three independent experiments (biological replicates) are shown. GraphPad Prism software was used for all statistical analyses. In Fig. 1B, 1G, 1I, S3A and S6C, one-way ANOVA with Dunnett’s multiple comparisons test was used; for Fig. 4D-4F, one-way ANOVA with Bonferroni’s post-hoc test was used. In Fig. 5B, 5D and 5F, statistical significance was determined by two-way ANOVA with Tukey’s multiple comparisons test. P-values are indicated as *P < 0.05, **P < 0.01, ***P < 0.001 and ****P < 0.0001. ns: P > 0.05. Error bars represent the standard error of the mean (SEM), as indicated in the figure legends.

## Supporting information

Combined supplementary data

Key Resources Table

## Acknowledgments

We thank Jayanta (Jay) Debnath for ATG14 KO (as well as its control) cells and A. Cook for contributions to early stages of the project.

## Data, Code, and Materials Availability

The plasmids are available by request at Addgene.org with no restrictions beyond those of the UBMTA. Requests for the cell lines should be submitted to: JHH. Except for the MD analysis, all experimental data were analyzed and plotted in GraphPad Prism (v10); molecular dynamics trajectories were analyzed with the Python packages listed above and are deposited at doi:10.5281/zenodo.25570600.

## Author Contributions

Conceptualization, J.H.H.; Methodology, Y.D., A.C.C., S.T., I.J.A., Z.W; Investigation, Y.D., A.C.C., S.T.; Visualization, Y.D., A.C.C. I.J.A.; Supervision, G.H., J.H.H. Writing - original draft, Y.D., A.C.C. and J.H.H. Writing - review and editing, all authors.

