## Supplementary material for "Structural basis for PI3KC3-C1-WIPI2 Positive Feedback in Autophagy": Combined supplementary data

[c]Aligning Science Across Parkinson's (ASAP) Collaborative Research Network, Chevy Chase, MD 20815, USA.

[d]Department of Theoretical Biophysics, Max Planck Institute of Biophysics, Frankfurt am Main, Germany

[e]Institute of Biophysics, Goethe University Frankfurt, 60438 Frankfurt am Main, Germany

[f]Helen Wills Neuroscience Institute, University of California, Berkeley, Berkeley, CA 94720, USA.

Corresponding author: James H. Hurley, email: jimhurley@berkeley.edu

This file contains:

Figures S1 to S8, with legends

Legend for Movie S1

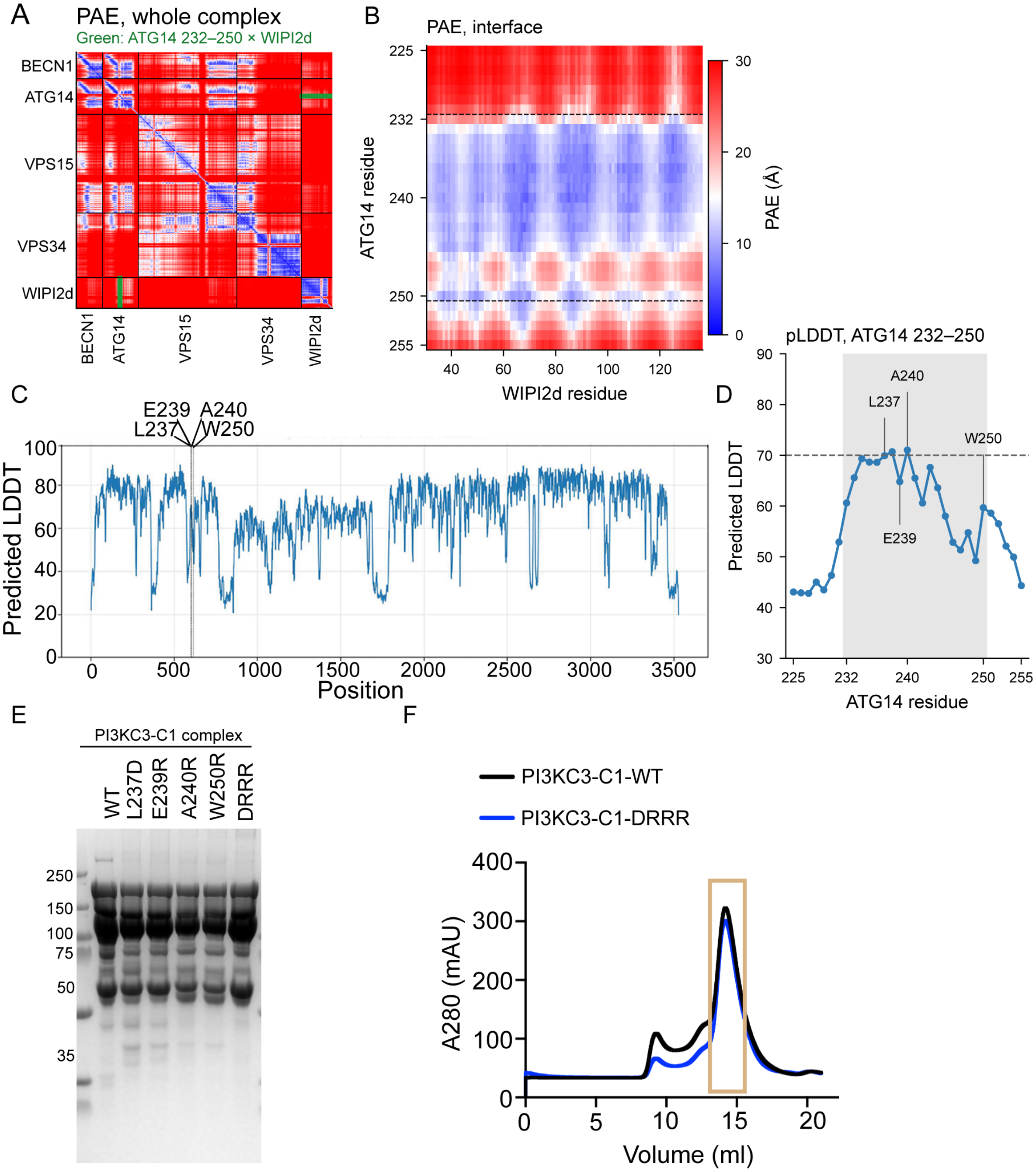



**Figure S1. AlphaFold 3 model of the PI3KC3-C1-WIPI2d complex and purification of the ATG14 mutant complexes**

**(A)** PAE plot of the whole PI3KC3-C1–WIPI2d model; chain boundaries are marked, and green boxes indicate the ATG14 (232–250)–WIPI2d interface. **(B)** Enlarged view of the PAE for ATG14 residues 225–255 against WIPI2d residues 31–136; dashed lines bound ATG14 232–250. **(C)** Per-residue pLDDT of PI3KC3-C1-WIPI2d. ATG14 residues L237, E239, A240 and W250 are marked.

**(D)** Per-residue pLDDT for ATG14 residues 225–255; the grey band marks residues 232–250, and the dashed line marks pLDDT = 70. **(E)** Coomassie-stained SDS-PAGE of purified PI3KC3-C1 complexes: WT, ATG14 single mutants (L237D, E239R, A240R, W250R) and the combined mutant DRRR. **(F)** Size-exclusion chromatography profiles of PI3KC3-C1-WT and - DRRR on a Superose 6 Increase 10/300 column. The boxed peak fractions were pooled for the experiments.

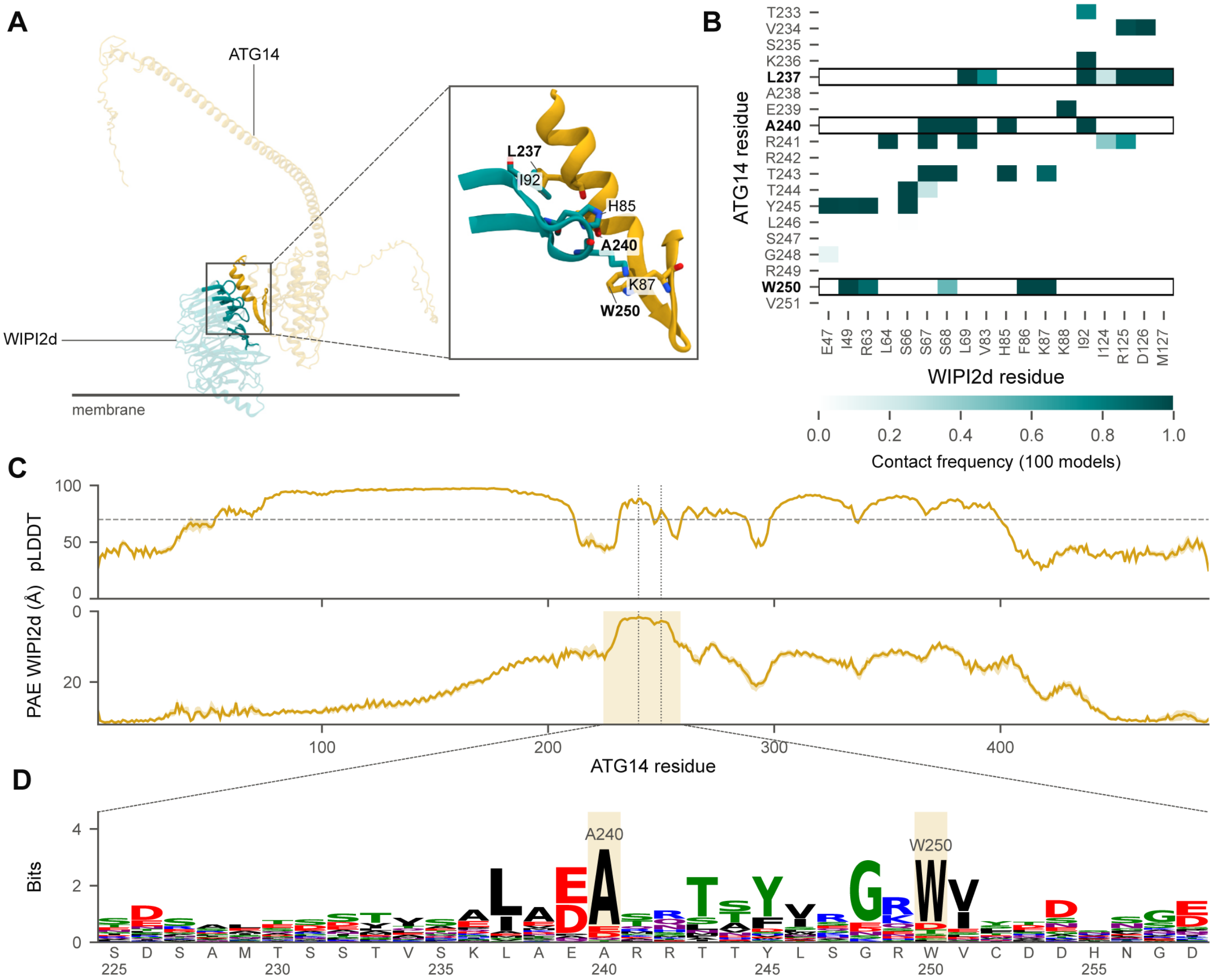



**Figure S2. AlphaFold 3 prediction of the ATG14-WIPI2d complex**

**(A)** AlphaFold 3 model of full-length WIPI2d (cyan) in complex with full-length ATG14 (gold), positioned relative to the membrane by superposition of ATG14 onto the membrane-bound PI3KC3-C1 complex. The line marks the local membrane surface (phosphate plane), the interface is shown opaque, and the rest of the complex transparent. Inset: magnified view of the boxed interface, with ATG14 L237, A240, and W250 and WIPI2d H85, K87, and I92 shown as sticks (nitrogen blue, oxygen red). **(B)** Frequency of residue–residue contacts (heavy atoms within 4 Å) between ATG14 233–251 and WIPI2d across 100 AlphaFold 3 models. Only WIPI2d residues with a contact frequency $\geqslant$ 0.3 are shown. Boxes highlight L237, A240, and W250. **(C)** Per-residue pLDDT of ATG14 (top) and minimum predicted aligned error (PAE; inverted scale) between each ATG14 residue and WIPI2d (bottom), shown as the median (line) and interquartile range (band) of 100 models. Dotted lines indicate A240 and W250. The shaded region (residues 225–258) is enlarged in D. **(D)** Sequence conservation of ATG14 residues 225–258 from 232 non-redundant homologues in the multiple sequence alignment (MSA) used for the AlphaFold 3 prediction. A240 and W250 are highlighted.

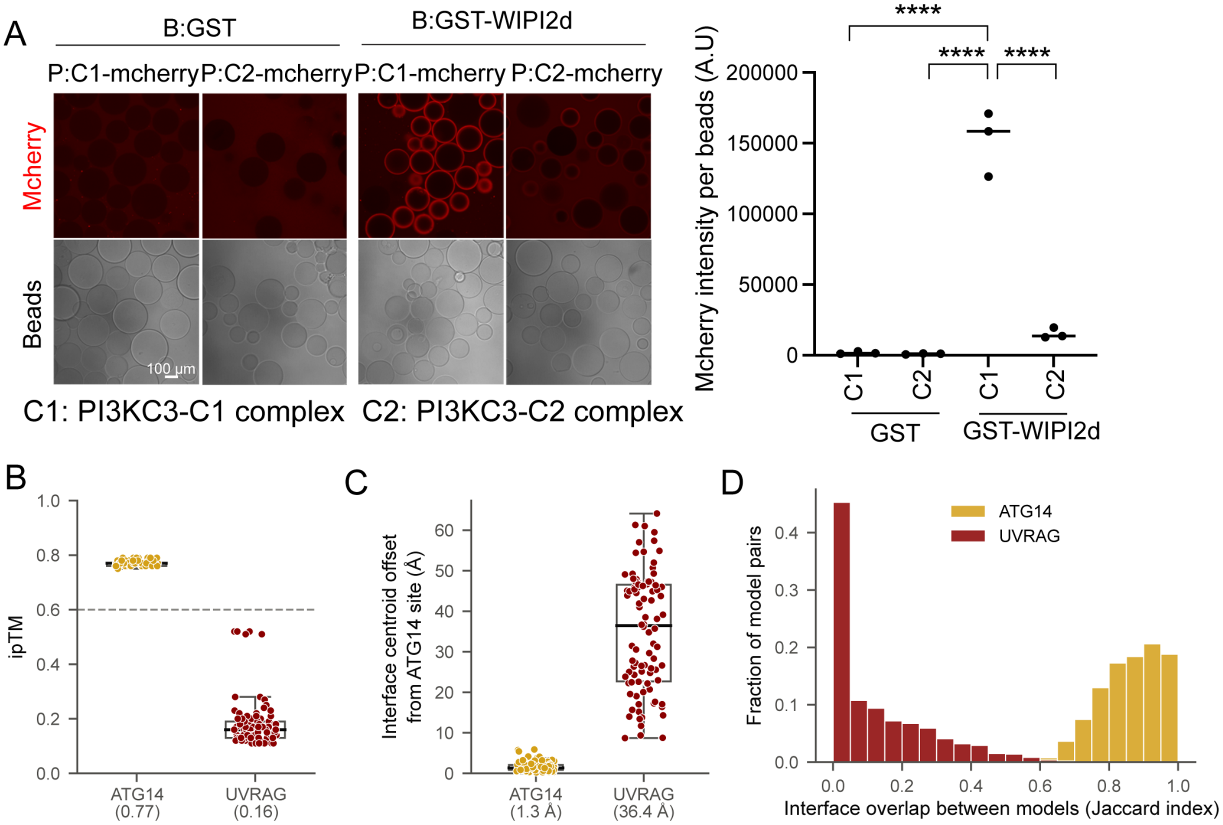



**Figure S3. WIPI2d preferentially binds the PI3KC3-C1 complex rather than PI3KC3-C2**

**(A)** Bead-binding assay. GST or GST-WIPI2d beads (B, bait) were incubated with mCherry-tagged PI3KC3-C1 or PI3KC3-C2 (P, prey). Top, mCherry; bottom, brightfield. Scale bar, 100 µm. The graph shows mCherry intensity per bead. Mean ± SEM; n = 3 independent experiments. One-way ANOVA with Dunnett's multiple comparisons test was used; $****P < 0.0001$. **(B-D)** Comparison of WIPI2d–ATG14 (gold) and WIPI2d–UVRAG (dark red) predictions, 100 models each. (B) Interface predicted TM-score (ipTM). The dashed line indicates 0.6. (C) Distance of the interface centroid of each model from the ATG14 binding site. (D) Distribution of the pairwise overlap (Jaccard index) of the WIPI2d interface residues between models. Box plots in (B) and (C) show the median and interquartile range; median values are given below the boxes.

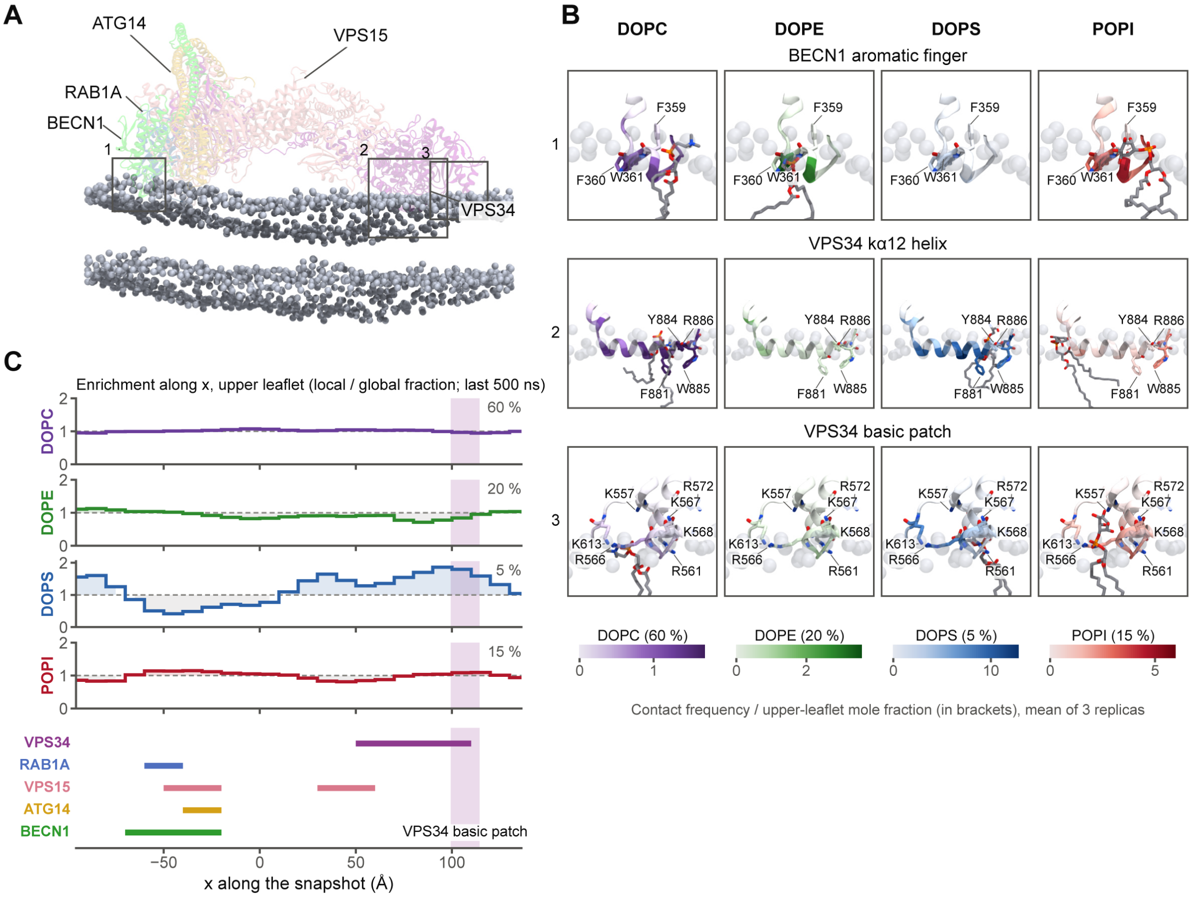



**Figure S4. Membrane contacts in simulations of the PI3KC3-C1 complex in the absence of WIPI2d in an early phagophore membrane without PI3P**

**(A)** PI3KC3-C1 complex after a 1 μs-long MD simulation on a membrane containing 60% DOPC, 20% DOPE, 5% DOPS and 15% POPI. Phosphate groups of lipids are shown as silver spheres. Boxes 1–3 mark the membrane-anchoring regions enlarged in (B). **(B)** Zoom-ins of the three membrane-anchoring regions, colored by contact frequency with different lipids (one per column, four columns in total) divided by their lipid mole fraction. Contacts were defined as a distance of less than 4 Å between heavy atoms, mean values of three independent replicates are shown. Lipids in contact with any residue of the given region in at least 30% of a simulation trajectory are drawn as licorice (C grey, O red, N blue, P orange). **(C)** Top: Local fraction of each lipid type divided by its overall fraction in the upper leaflet, along the horizontal axis of the snapshot in A. Each profile is computed from the last 500 ns of three independent simulation replicates, after superposing every frame in the membrane plane onto the frame shown in snapshot A. Percentages give the mole fractions of each lipid in the membrane. The purple shaded band marks the VPS34 basic patch (K557, R561, R566, K567, K568, R572, K613). Bottom: footprint of different subunits of the complex along the x axis in A. Lines indicate the ranges where each subunit has heavy atoms within 15 Å of the upper-leaflet phosphate plane in ⩾ 50 % of frames.

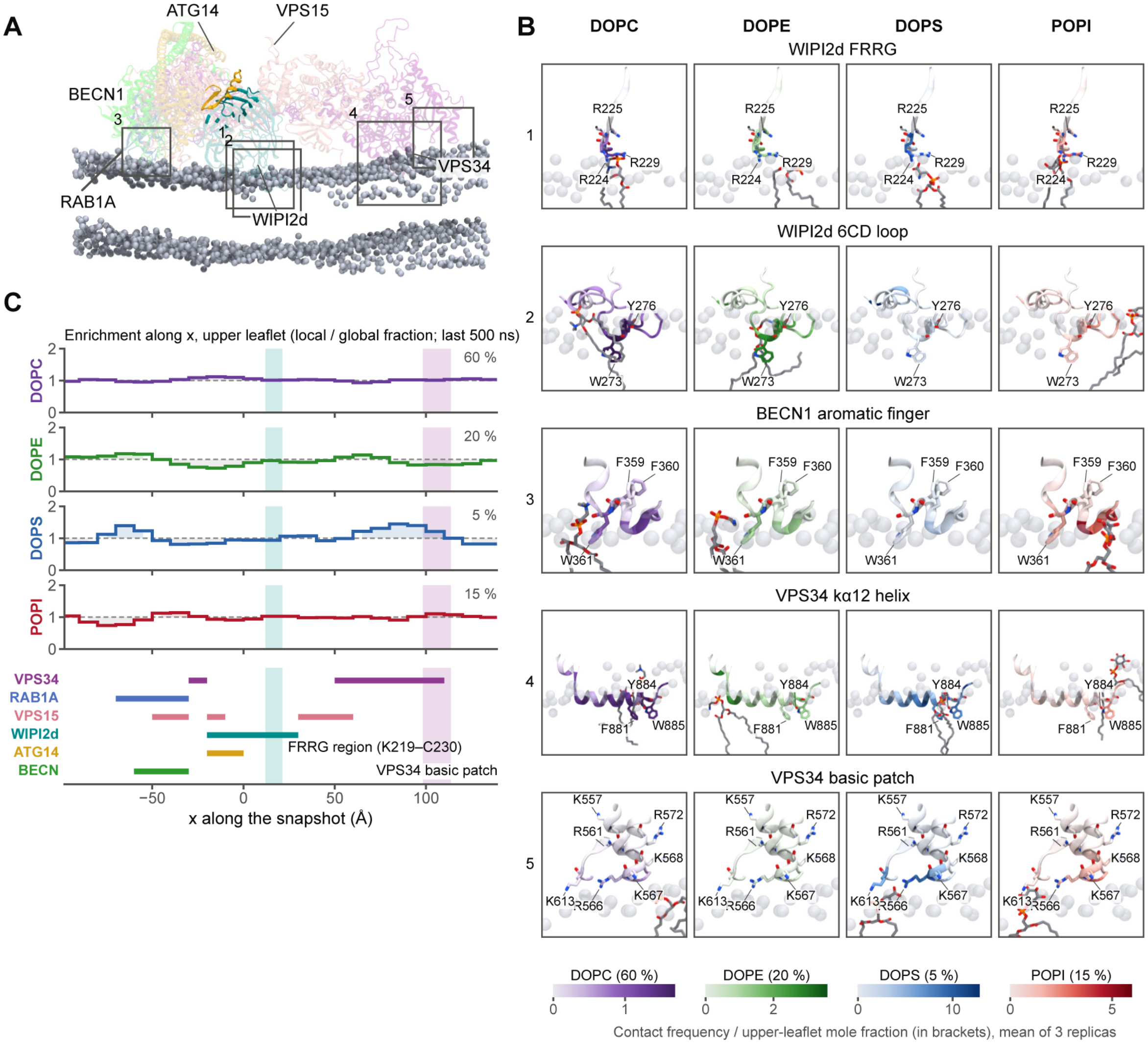



**Figure S5. Membrane contacts in simulations of the PI3KC3-C1–WIPI2d complex in an early phagophore membrane without PI3P**

**(A)** Full complex after a 1 μs-long MD simulation viewed from the WIPI2d side, on a membrane containing 60% DOPC, 20% DOPE, 5% DOPS and 15% POPI. Phosphate groups of lipids are shown as silver spheres. Boxes 1–5 mark the membrane-anchoring regions enlarged in (B). **(B)** Zoom-ins of the five membrane-anchoring regions, colored by contact frequency with different lipids (one per column, four columns in total) divided by their lipid mole fraction. Contacts were defined as a distance of less than 4 Å between heavy atoms, mean values of three independent replicates are shown. Lipids in contact with any residue of the given region in at least 30% of a simulation trajectory are drawn as licorice (C grey, O red, N blue, P orange). **(C)** Top: Local fraction of each lipid type divided by its overall fraction in the upper leaflet, along the horizontal axis of the snapshot in A. Each profile is computed from the last 500 ns of three independent simulation replicates, after superposing every frame in the membrane plane onto the frame shown in snapshot A. Percentages give the mole fractions of each lipid in the membrane. Shaded bands mark the WIPI2d FRRG region (K219–C230, cyan) and the VPS34 basic patch (K557, R561, R566, K567, K568, R572, K613; purple). Bottom: footprint of different subunits of the complex along the x axis in A. Lines indicate the ranges where each subunit has heavy atoms within 15 Å of the upper-leaflet phosphate plane in ⩾ 50 % of frames.

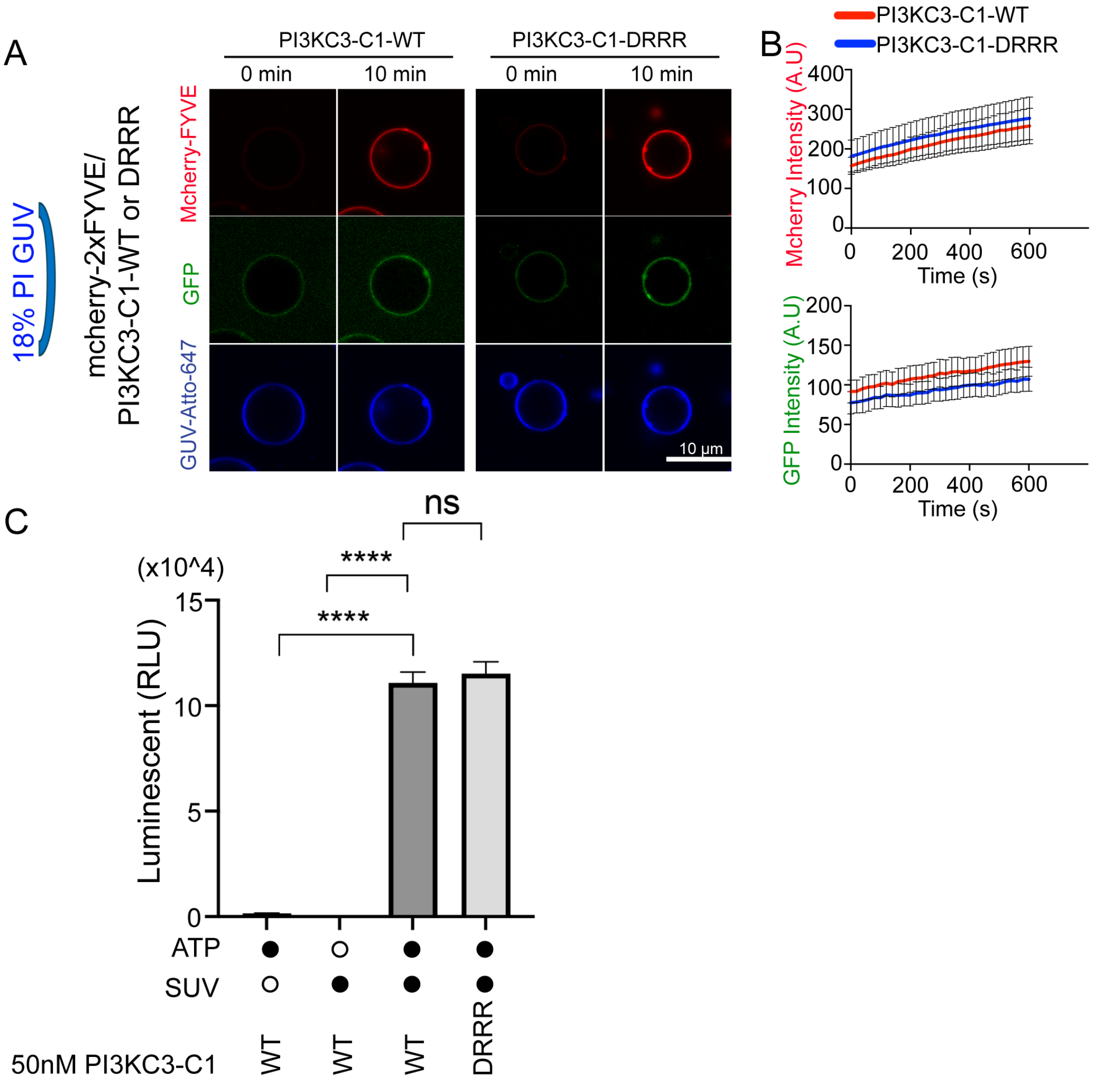



**Figure S6. The DRRR mutation does not detectably affect the basal membrane binding or lipid kinase activity of PI3KC3-C1**

**(A)** GUV-based kinase assay. GUVs containing 18% Liver PI were incubated with mCherry-2xFYVE, which reports PI3P, and PI3KC3-C1-GFP WT or DRRR in the presence of ATP. Representative images at 0 and 10 min are shown. Scale bar, 10 µm. **(B)** Time course of mCherry-2xFYVE (top) and PI3KC3-C1-GFP (bottom) intensity on GUV membranes. Mean ± SEM of individual GUVs pooled from three independent experiments, each with a separate GUV preparation: 67 GUVs for PI3KC3-C1-GFP WT and 53 for PI3KC3-C1-GFP DRRR. No statistical test was applied. **(C)** ADP-Glo kinase assay of 50 nM PI3KC3-C1 WT or DRRR with PI-containing SUVs (20% Liver PI) and ATP (250 µM). Reactions without ATP or without SUVs served as controls. Mean + SEM; $n = 3$. One-way ANOVA with Dunnett's multiple comparisons test was used. ****$P < 0.0001$; ns, not significant.

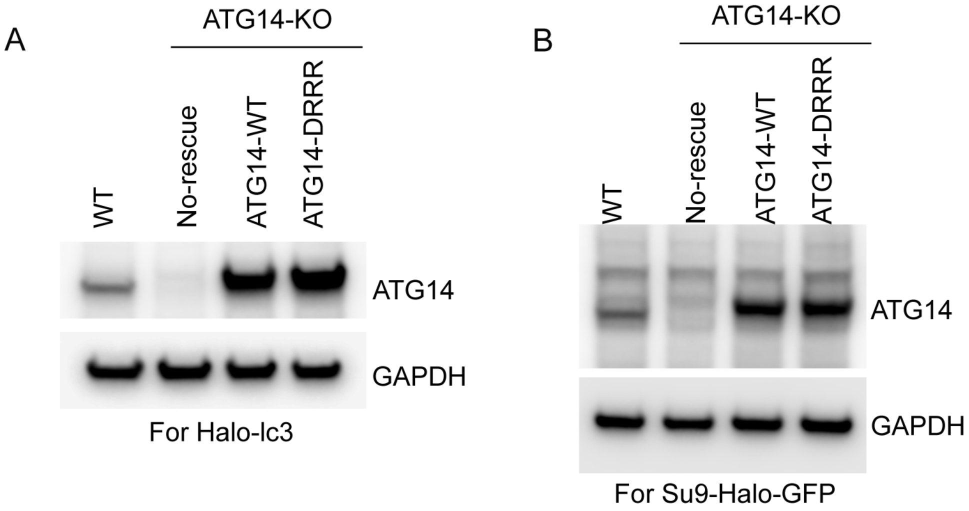


**Figure S7. Validation of the ATG14-KO rescue cell lines**

**(A, B)** Immunoblots of ATG14 in WT and ATG14-KO cells (unrescued, or rescued with ATG14-WT or -DRRR) stably expressing Halo-LC3 (A) or Su9-Halo-GFP (B). GAPDH, loading control.

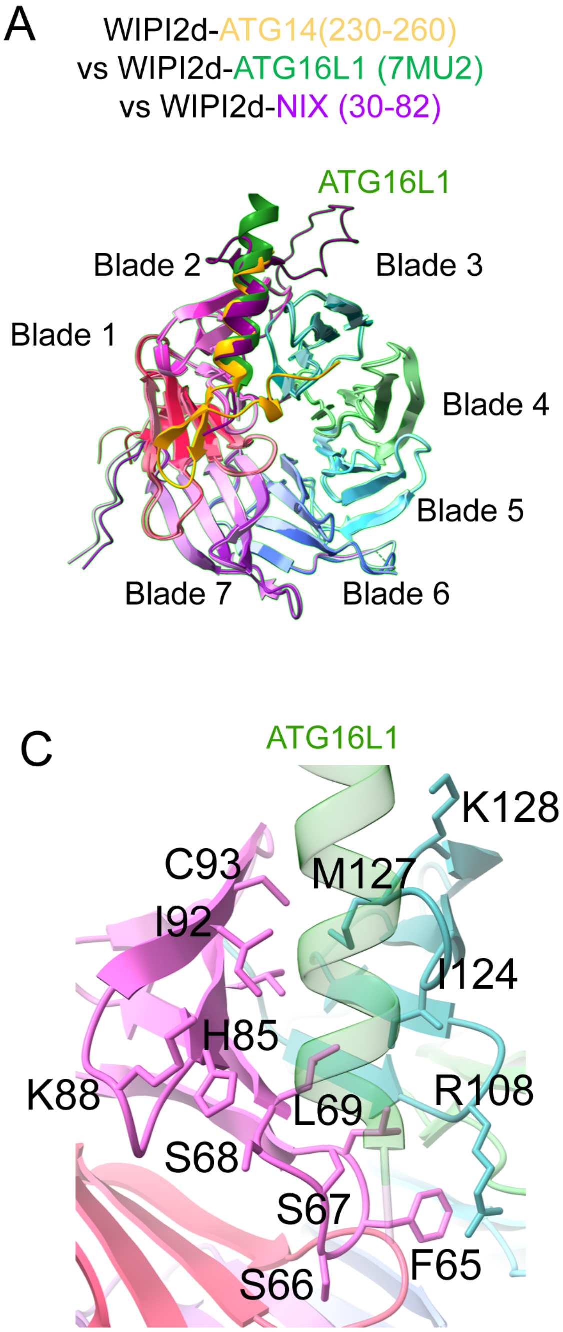


**Figure S8. ATG14, ATG16L1 and NIX bind the same site on WIPI2d**

**(A)** Superposition of the AlphaFold model of WIPI2d–ATG14(230–260) (ATG14, orange), the crystal structure of WIPI2d–ATG16L1 (PDB: 7MU2, ref. 23; ATG16L1, green) and the AlphaFold 3 model of WIPI2d–NIX(30–82) (NIX, purple). The blades of the WIPI2d β-propeller are labeled 1–7. **(B–D)** Close-up views of the WIPI2d interface with ATG14 (B; this study), ATG16L1 (C; PDB: 7MU2) and NIX (D; Adriaenssens et al., 2025, ref. 19). Interface residues are shown as sticks.

**Movie S1.** Assembly and dynamics of the PI3KC3-C1 complex, Rab1a and WIPI2d on the membrane. The WIPI2d 6CD loop and the ATG14-WIPI2d interface are highlighted.
